# Preferential recruitment of a metazoan retroelement to CENP-A chromatin

**DOI:** 10.64898/2026.12.08.772265

**Authors:** Tyler L. McDermott, Harshita Akella, Daniel D’Souza, Bianca I. Planeta, Barbara G. Mellone

## Abstract

Across eukaryotes, diverse retroelements repeatedly accumulate at centromeres with markedly different DNA compositions. The mechanisms underlying this association remain poorly understood. Here we investigate the basis for the centromeric enrichment of the LINE-like retroelement G2/Jockey-3 in Drosophila melanogaster. We show that Jockey-3 ORF1 protein (ORF1p) promotes nuclear and centromeric localization of the endonuclease-reverse transcriptase ORF2p. A conserved ten-amino-acid motif within ORF1p is sufficient to confer nuclear localization and centromeric enrichment on ORF2p and a heterologous protein. ORF1p preferentially associates with chromatin containing the centromeric histone variant CENP-A, both within and outside centromeres. This recruitment can occur at centromeres assembled de novo on engineered DNA arrays, demonstrating that native centromeric DNA is not required. Together, these findings support recruitment to CENP-A chromatin as a potential explanation for the recurrent accumulation of distinct retroelement types at centromeres across diverse host lineages.

## Introduction

Centromeres are regions of specialized chromatin that ensure the faithful segregation of chromosomes during cell division by directing kinetochore assembly and microtubule attachment. In most eukaryotes, centromere identity is marked by chromatin containing the evolutionarily conserved histone H3 variant CENP-A (also known as CENH3 in plants, and Cid in Drosophila)^1,2^. Experimental studies in Drosophila show that CENP-A can promote the formation of functional ectopic centromeres^3,4,5^. Despite their universally conserved role in chromosome segregation, centromeres often consist of satellite repeats and interspersed transposable elements (TEs) whose rapid turnover results in substantial divergence in overall centromeric DNA composition even among closely related species^6–9^.

Transposable elements are mobile genetic elements that can move or copy themselves within the host genome. They are broadly grouped by their transposition mechanisms, with retroelements forming a major class that mobilizes through an RNA intermediate using a “copy-and-paste” strategy^10,11^. This mode of replication enables retroelements to amplify efficiently, but their mobilization can disrupt genes and generate DNA double-strand breaks^12,13^. Their persistence is shaped by both host silencing pathways and selection against deleterious insertions^14–17^. Consequently, some retroelements have evolved non-random insertion preferences that favor genomic environments where their propagation is less detrimental to the host^12,16,18^.

Centromeres may provide a favorable environment for retroelement persistence because they are often gene-poor, have suppressed meiotic recombination, and tolerate extensive sequence turnover^19–21^.

Retroelements are recurrent components of centromeric DNA across a wide range of taxa, including Drosophila^22^, maize^23,24^, rice^25^, humans^26^, fungi^27^, marsupials^28^, gibbons^29^, bats^30^, and Arabidopsis^31^, with Long Terminal Repeat (LTR) elements being the dominating class in plants and fungi and non-LTR elements in animals^22^. Although host silencing pathways suppress retroelement activity^17^, transcription of centromeric retroelements has been documented in maize, rice and Drosophila^23,25,32^. Thus, centromeres may serve as genomic niches where retroelements retain access to transcription while limiting disruption of protein-coding genes.

Targeting specificity can be achieved through recognition of specific DNA sequences or features of the surrounding chromatin. For example, the non-LTR retroelement R2 recognizes a conserved target sequence within 28S ribosomal DNA^33^, whereas the integrase chromodomain of the fungal LTR retroelement MAGGY binds histone H3K9me2 and H3K9me3 to direct integration toward heterochromatin^34^.

At centromeres, evidence for chromatin-linked targeting comes from the Arabidopsis LTR retroelement Tal1, which preferentially integrates into regions occupied by CENH3. Experimental expansion of CENH3 occupancy produces a corresponding expansion of integration sites^35^. A central question is whether recruitment to CENP-A chromatin provides a shared route to centromeres across distinct retroelement types and host lineages.

In Drosophila melanogaster, CENP-A is concentrated on genomic islands composed largely of retroelements embedded within extensive arrays of simple satellite repeats^22^. Among these elements, the non-LTR retroelement G2/Jockey-3 (hereafter Jockey-3) is the only repeat shared across all five centromeres and is actively transcribed^22,32^. Jockey-3 is also associated with all centromeres in D. simulans, and with a subset of centromeres in D. mauritiana and D. sechellia, despite extensive turnover of centromeric satellites among these species^8^. Its association with centromeres of markedly different sequence compositions makes Jockey-3 a compelling model for investigating how retroelements associate with centromeres.

The enrichment of Jockey-3 at centromeres could arise from two non–mutually exclusive mechanisms. One possibility is post-insertion selection, in which centromeric insertions are preferentially retained. The second possibility is that Jockey-3 has evolved a mechanism for inserting preferentially into centromeric regions. Consistent with the latter hypothesis, recent Jockey-3 insertions are enriched at centromeres relative to euchromatic and non-centromeric-heterochromatic regions^36^ and are preferentially associated with CENP-A chromatin^32^.

Element-encoded proteins can specify localization and integration preferences within the genome. The C-terminal region of Tal1 integrase determines its preference for centromeric integration^35^, and a substitution in the corresponding domain of HIV-1 integrase redirects integration towards centromeres^37^. In the Drosophila telomeric retroelement HeT-A, its Gag protein localizes to chromosome ends and recruits TART Gag^38^. These examples illustrate how element-encoded proteins can promote association with particular chromosomal regions. Whether Jockey-3’s gene products promote recruitment to centromeric chromatin is unknown.

Non-LTR retroelements share a broadly conserved mobilization cycle that provides the framework in which such targeting mechanisms act. Studies of mammalian LINE-1 show that the element’s RNA associates with its encoded proteins, ORF1p and ORF2p, to form cytoplasmic ribonucleoprotein complexes (RNPs)^39,40^. These proteins preferentially mobilize the RNA from which they were translated, a phenomenon termed cis preference^40,41^. Following nuclear access, integration proceeds through target-primed reverse transcription (TPRT). In this process, the element-encoded endonuclease nicks the target DNA, exposing a 3’ hydroxyl group that primes reverse transcription of the element’s RNA at the insertion site^42,43^.

Like mammalian LINE-1, Jockey-3 contains two open reading frames^22,36^. ORF1p has a predicted zinc-finger–associated domain, whereas ORF2p contains predicted endonuclease and reverse-transcriptase domains^36^. Despite this shared organization, the primary sequence and predicted domain composition of Jockey-3 ORF1p differ from those of LINE-1 ORF1p. How Jockey-3’s proteins contribute to the element’s centromeric association remains unresolved.

Here, we use inducible transgenes to investigate whether the transposition machinery of Jockey-3 is recruited to centromeres. Activation of eJockey-3 increases its DNA copy number, consistent with retrotransposition, and induces centromere-enriched DNA damage and developmental defects. Analysis of its two encoded proteins reveals that ORF1p promotes nuclear and centromeric localization of ORF2p, with efficient recruitment favored when both proteins are expressed from the same RNA. Within ORF1p, we identify a ten-amino-acid motif sufficient to confer both localization activities on ORF2p. Chromatin profiling and localization on induced de novo centromeres further link ORF1p recruitment to CENP-A chromatin across distinct genomic contexts, including sites lacking native centromeric DNA sequences.

These findings support a model in which shared chromatin features contribute to retroelement accumulation at centromeres of divergent DNA composition.

## Results

### eJockey-3 activation induces DNA damage and mitotic accumulation

Jockey-3 contains two partially overlapping open reading frames (ORFs), with ORF2 beginning upstream of the ORF1 stop codon in a different reading frame, flanked by 5’ and 3’ untranslated regions (UTRs). Our sequence and structural analyses predict an RNA Recognition Motif (RRM) and CCHC zinc-knuckle domain in ORF1p, and endonuclease (EN) and reverse-transcriptase (RT) domains in ORF2p (Fig. 1A; Methods). To investigate Jockey-3 activity in vivo, we generated an inducible, full-length transgene based on its consensus sequence, including 5’ and 3’ UTRs, under the UASz promoter^44^ (hereafter eJockey-3, for engineered Jockey-3). We included a unique combination of SNPs within a 25-bp region of the 3’ UTR to create a barcode distinguishing the transgene from endogenous Jockey-3 copies.

**Figure 1.**
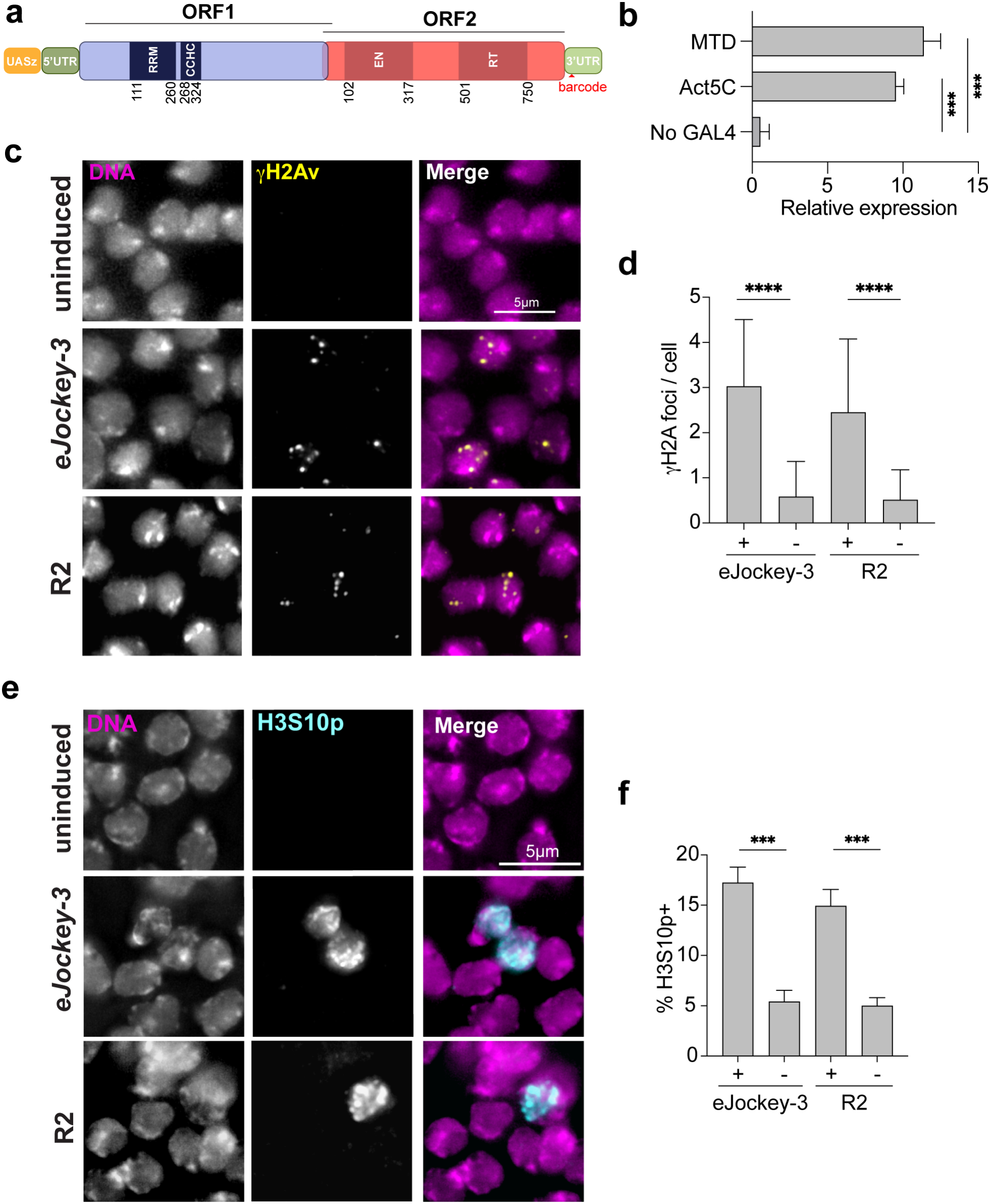
eJockey-3 activation induces DNA damage and mitotic accumulation a) Schematic of eJockey-3, showing the UASz promoter, 5[ and 3[ untranslated regions (UTRs), overlapping open reading frames (ORFs), predicted protein domains and the SNP-based barcode within the 3[ UTR. RRM, RNA recognition motif; CCHC, zinc-knuckle domain; EN, endonuclease; RT, reverse transcriptase. Numbers indicate amino acid positions within the respective proteins. b) Relative eJockey-3 RNA expression measured by RT-qPCR in whole larvae (Act5C-GAL4) or adult ovaries (MTD-GAL4). Transgene RNA was detected using a barcode-specific primer pair, normalized to Rp49 and expressed relative to the corresponding uninduced tissue controls. Bars show the mean ± SD of three cDNA preparations from separate pools of ten ovaries or ten larvae each. *** P < 0.001, unpaired t-test. c) Representative immunofluorescence images of third-instar male larval brain monolayers from uninduced controls and larvae expressing eJockey-3 or R2 under elav-GAL4. γH2Av is shown in yellow and DNA stained with DAPI in magenta. Individual channels are shown in grayscale. d) Number of γH2Av foci per cell in induced (+) and uninduced (−) eJockey-3 and R2 male larval brains. Bars show mean ± SD (N = 3 brains per genotype; n = 162 cells per brain). **** P < 0.0001, unpaired t-test. e) Representative immunofluorescence images of third-instar male larval brain monolayers from uninduced controls and larvae expressing eJockey-3 or R2 under elav-GAL4. Phosphorylated histone H3 Ser10 (H3S10p) is shown in cyan, and DNA stained with DAPI in magenta. Individual channels are shown in grayscale. f) Percentage of H3S10p-positive cells in induced (+) and uninduced (−) eJockey-3 and R2 male larval brains. Bars show mean ± SD (N = 3 brains per genotype and condition; n = 213 cells per brain). *** P < 0.001, unpaired t-test.

We first tested whether the transgene could be induced in somatic and germline tissues. We extracted RNA from whole larvae expressing eJockey-3 under the ubiquitous Act5C-GAL4 driver and from adult ovaries expressing eJockey-3 under the maternal germline MTD-GAL4 driver. Transgene RNA levels were measured by RT-qPCR using a barcode-specific primer pair. Expression increased 9.5-fold in larvae and 11.4-fold in ovaries relative to the respective uninduced controls confirming inducible expression in both tissues (Fig. 1B).

Expression of the mammalian non-LTR retroelement LINE-1 can induce DNA double-strand breaks^13^. To determine whether eJockey-3 expression similarly results in DNA damage, we induced the transgene in male larval brains using the pan-neuronal elav-GAL4 driver and performed immunofluorescence (IF) staining for γH2Av, a marker of the DNA double-strand break response^45^. We observed a sixfold increase in γH2Av foci relative to uninduced controls, from an average of 0.5 to 3 foci per cell. For comparison, we analyzed brains expressing the non-LTR retroelement R2, which transposes specifically into rDNA loci^46,47^ and observed a similar increase in γH2Av foci (Fig. 1C-D, Fig. S1A). These results indicate that eJockey-3 expression induces DNA damage in somatic cells.

To assess whether eJockey-3 expression alters the proportion of cells in mitosis, we stained larval brain squashes for phosphorylated histone H3 Ser10 (H3S10p), a mitotic marker^48^. Expression of either eJockey-3 or R2 under elav-GAL4 increased the percentage of H3S10p-positive cells approximately threefold relative to uninduced sibling controls (Fig. 1E–F). This accumulation of mitotic cells is consistent with a mitotic delay.

We also examined the developmental consequences of eJockey-3 expression using eye-specific (eye-GAL4) and ubiquitous (Act5C-GAL4) drivers. Expression in the eye led to morphological defects ranging from mild to severe (Fig. S1B-C). All genotypes produced pupae, but ubiquitous expression of eJockey-3 severely reduced adult eclosion, with very few pupae hatching to adults compared with nearly all pupae in either control genotype (Fig. S1D). Collectively, these observations show that eJockey-3 activation induces DNA damage, is associated with mitotic accumulation, and disrupts host development.

### Centromeric enrichment of DNA damage and Jockey-3 ORF2p

The enrichment of endogenous Jockey-3 copies at centromeres prompted us to ask whether DNA damage following eJockey-3 activation occurs preferentially at centromeres. We examined γH2Av foci in larval brains expressing eJockey-3 or R2 under elav-GAL4 and in uninduced controls, using CENP-A and fibrillarin to mark centromeres and nucleoli, respectively (Fig. 2A).

**Figure 2.**
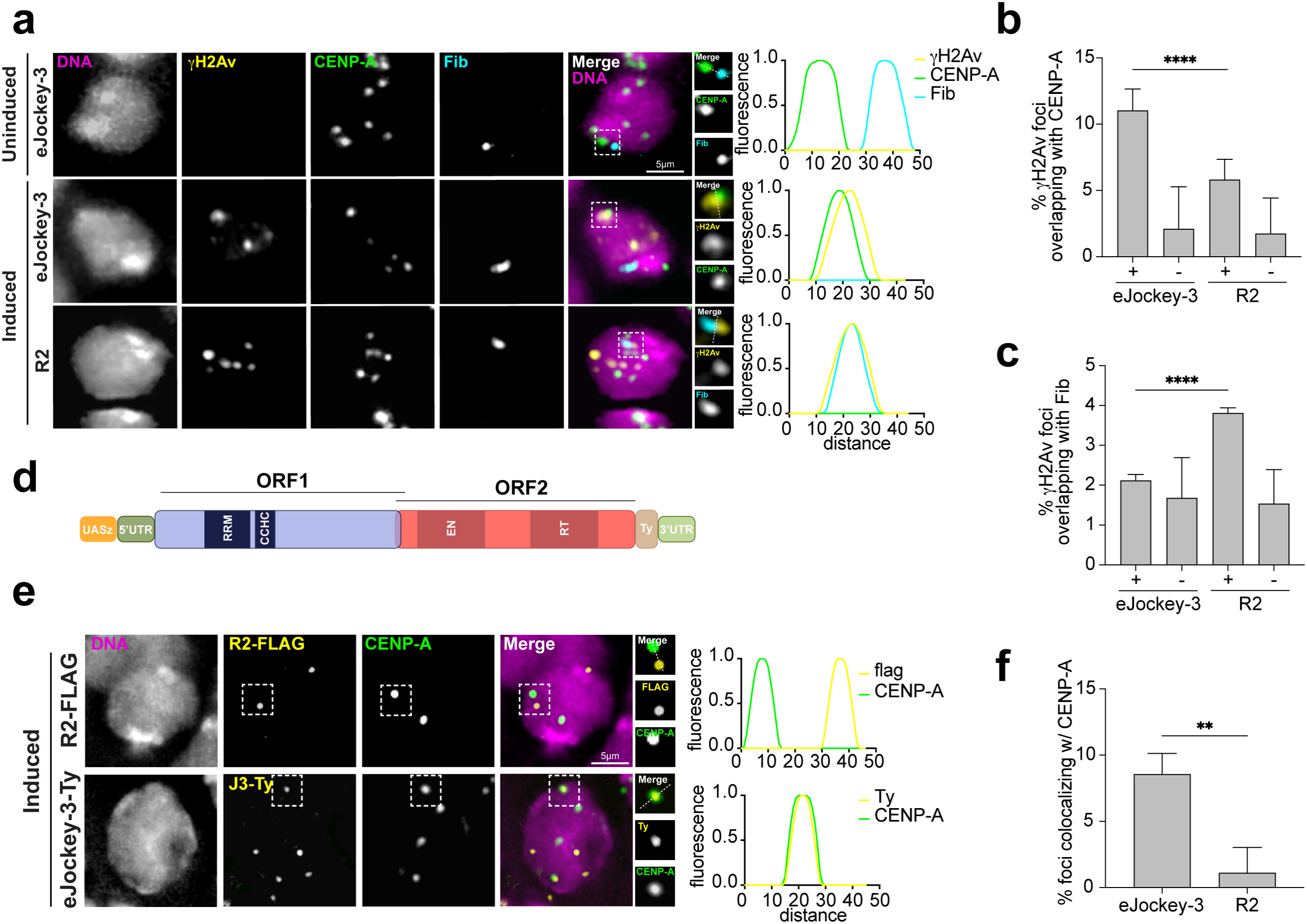
Centromeric enrichment of DNA damage and Jockey-3 ORF2p a) Representative immunofluorescence images of third-instar larval brain monolayers from uninduced eJockey-3 controls and larvae expressing eJockey-3 or R2 under elav-GAL4. γH2Av is shown in yellow, CENP-A in green, fibrillarin in cyan and DNA stained with DAPI in magenta. Individual channels are shown in grayscale. Dashed boxes indicate regions enlarged in the insets; fluorescence profiles along the indicated lines are shown to the right. b–c) Percentage of γH2Av nuclear foci colocalizing with CENP-A (B) or fibrillarin (C) in induced (+) and uninduced (−) larval brains. Bars show mean ± SD (N = 3 brains per genotype; n = 148 cells per brain). **** P < 0.0001, unpaired t-test. d) Schematic of eJockey-3-Ty, showing the UASz promoter, 5[ and 3[ UTRs, overlapping ORFs, predicted protein domains and an in-frame C-terminal Ty tag on ORF2. e) Representative immunofluorescence images of third-instar larval brain monolayers expressing R2-FLAG or eJockey-3-Ty under elav-GAL4. FLAG or Ty signal is shown in yellow, CENP-A in green and DNA stained with DAPI in magenta. Individual channels are shown in grayscale. Dashed boxes indicate regions enlarged in the insets; fluorescence profiles along the indicated lines are shown to the right. f) Percentage of nuclear eJockey-3-Ty or R2-FLAG foci colocalizing with CENP-A. Bars show mean ± SD (N = 3 brains per genotype; n = 124 cells per brain). **P < 0.01, unpaired t-test.

In brains expressing eJockey-3, 11% of γH2Av foci colocalized with CENP-A, compared with 2.1% in uninduced controls, representing an approximately fivefold increase in the proportion of centromere-associated damage foci (Fig. 2B). Thus, eJockey-3 activation increases both the overall abundance of DNA damage foci and the proportion associated with centromeres.

The distribution of γH2Av foci differed between the two retroelements. In brains expressing R2, 5.8% of γH2Av foci colocalized with CENP-A, compared with 11% in brains expressing eJockey-3. Conversely, a greater proportion of γH2Av foci colocalized with fibrillarin following R2 expression than following eJockey-3 expression (3.8% vs. 2.1%; Fig. 2C). These contrasting patterns are consistent with the known enrichment of Jockey-3 copies with centromeres and the insertion specificity of R2 for rDNA.

We then examined whether ORF2p expressed from the full-length element localizes to centromeres. We generated a full-length eJockey-3 construct carrying an in-frame C-terminal Ty tag on ORF2, retaining ORF1 and both UTRs, and confirmed its expression (eJockey-3-Ty; Fig 2D, S2A). Following induction with elav-GAL4, we quantified the proportion of ORF2p-Ty foci colocalizing with CENP-A or rDNA in larval brains and compared these frequencies with those of R2 FLAG-tagged at its single ORF^47^.

We found that 8.5% of nuclear ORF2-Ty foci colocalized with CENP-A, compared with 1% of nuclear R2-FLAG foci, an approximately eightfold difference (Fig. 2E-F). Conversely, 19.2% of nuclear R2-FLAG foci colocalized with rDNA, visualized by FISH using an 18S probe, compared with 2.6% of nuclear ORF2-Ty foci (Fig. S2B-C). These contrasting localization patterns mirror the genomic distributions of the respective elements, supporting a link between protein localization and insertion-site preference.

### eJockey-3 activation increases DNA copy number and impairs progeny viability

Having observed developmental defects following somatic expression of eJockey-3, we examined the consequences of expression in the maternal germline. We used MTD-GAL4 to induce eJockey-3 during oogenesis and crossed expressing females to males carrying the transgene or to control males (Fig. 3A). These crosses allowed us to assess progeny viability and collect embryos for molecular analysis.

**Figure 3.**
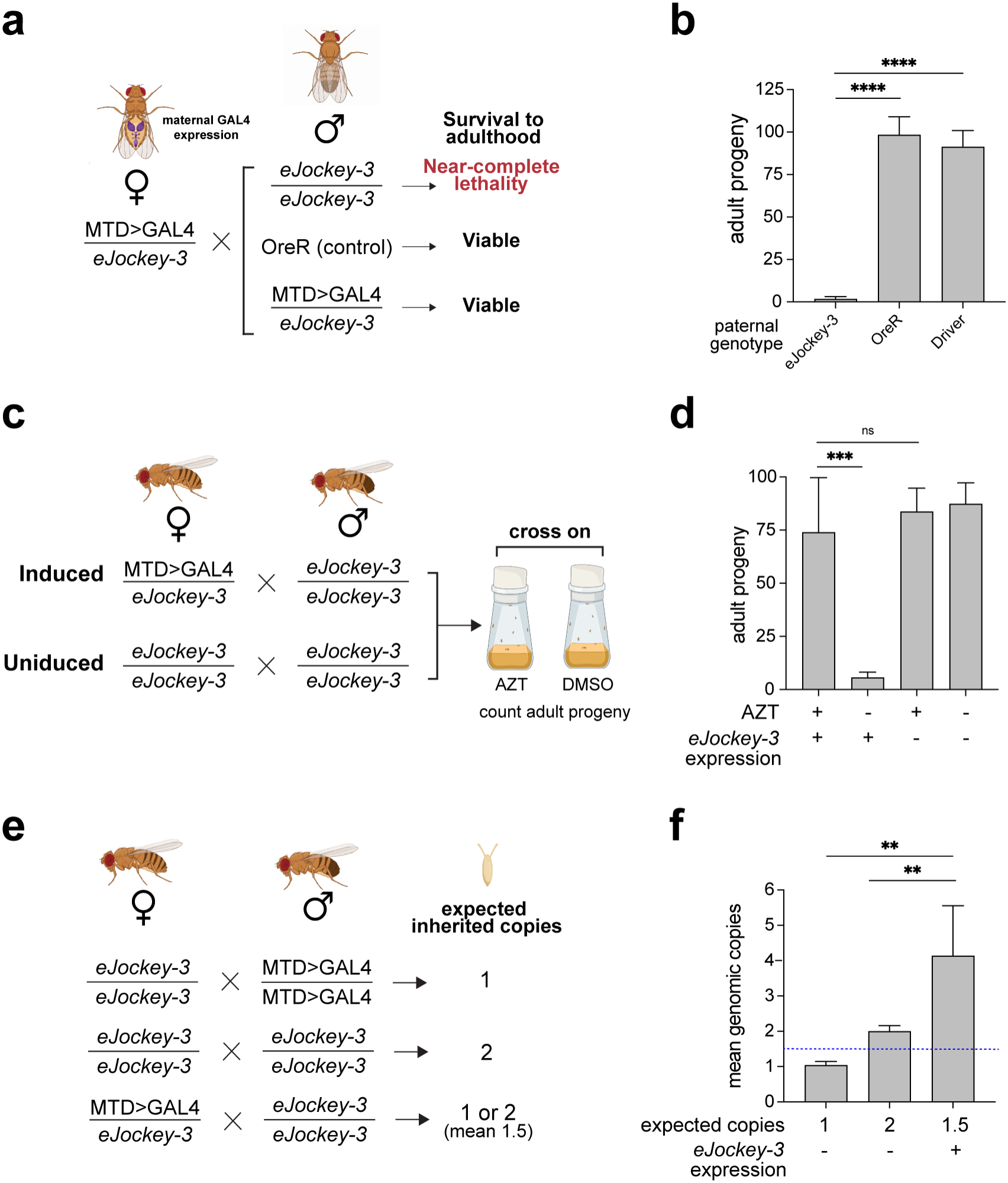
eJockey-3 activation increases DNA copy number and impairs progeny viability a) Mating scheme for viability assay. Females expressing eJockey-3 in ovaries under MTD-GAL4 were crossed to males from a laboratory stock (OreR) or the UASz-eJockey-3 homozygous stock. Only the latter produced inviable progeny. b) Viability assay for progeny from the crosses shown in A plus the additional control of MTD-GAL4; UASz-eJockey-3 females crossed to MTD-GAL4 males. The genotypes indicated in the plot are those of the males. **** P < 0.0001 (unpaired t-test). Bars show mean ± SD of three replicate crosses. c) Mating scheme for viability assay following AZT treatment. MTD-GAL4; UASz-eJockey-3 females were crossed to UASz-eJockey-3 males on food with or without AZT. Controls were UASz-eJockey-3 females and males crossed together. d) Viability assay for progeny from the crosses shown in C. Plus (+) indicates the presence of the drug and/or the expression of UASz-eJockey-3 under MTD-GAL4. *** P < 0.001 (unpaired t-test). Bars show mean ± SD of three replicate crosses. e) Crossing schemes for the eJockey-3 copy-number assay. Homozygous UASz-eJockey-3 females were crossed to MTD-GAL4 males or homozygous UASz-eJockey-3 males, producing embryos expected to inherit one or two transgene copies, respectively. Females expressing eJockey-3 under MTD-GAL4 were crossed to homozygous UASz-eJockey-3 males, producing embryos expected to inherit one or two copies in equal proportions, corresponding to an average of 1.5 copies per genome. f) eJockey-3 copy number measured by droplet digital PCR (ddPCR) in embryo progeny from the crosses shown in E. The blue dotted line indicates the expected average of 1.5 inherited copies per genome for the experimental cross. ** P < 0.01, unpaired t-test. Bars show mean ± SD of three replicate crosses.

Females expressing eJockey-3 produced viable progeny when crossed to Oregon-R (OreR) control males. In contrast, crosses to males homozygous for eJockey-3 produced very few adult progeny (Fig. 3B).

Embryos from these crosses appeared morphologically normal through late embryogenesis but largely failed to hatch (Fig. S3A-B), indicating that lethality occurred predominantly before larval development. Thus, maternal germline expression of eJockey-3 permits egg production, but progeny viability is severely reduced in crosses to males carrying the transgene.

To assess whether reverse-transcriptase activity contributes to the lethality associated with eJockey-3 expression, we tested the effect of azidothymidine (AZT), a reverse transcriptase inhibitor shown to suppress LINE-1 retrotransposition^49,50^. Females expressing eJockey-3 under MTD-GAL4 were crossed to males homozygous for eJockey-3 on food supplemented with AZT or the solvent DMSO. Crosses between homozygous eJockey-3 females and males lacking the GAL4 driver served as uninduced controls (Fig. 3C).

AZT treatment increased the mean number of adult progeny from the induced cross approximately 13-fold, from 5.6 with DMSO to 74 with AZT (Fig. 3D). Adult progeny numbers from AZT-treated induced crosses did not differ significantly from those of AZT-treated uninduced controls. This suppression of the viability defect is consistent with a contribution of reverse-transcriptase activity to the developmental consequences of eJockey-3 expression.

The suppression of lethality by AZT prompted us to examine whether eJockey-3 expression also increases its DNA copy number. We performed droplet digital PCR (ddPCR) on DNA isolated from pools of approximately 1,000 embryos collected 0-12 h after egg laying. The assay targeted the SNP-based barcode in the 3’ UTR to distinguish the transgene from endogenous Jockey-3 copies, with CENP-C serving as a normalization control. Embryos from crosses between MTD-GAL4/eJockey-3 females and homozygous eJockey-3 males were expected to inherit one or two transgene copies in equal proportions, giving an average of 1.5 copies per genome. Two uninduced control crosses generated embryos expected to inherit one or two copies each (Fig. 3E).

While the control samples produced copy numbers consistent with their expected inheritance, embryos from the induced cross contained an average of approximately four eJockey-3 copies per genome, exceeding the expected average of 1.5 (Fig. 3F). This increase is consistent with de novo eJockey-3 retrotransposition. Together, the copy-number increase and AZT-mediated suppression of the viability defect support a contribution of retrotransposition-related activity to the consequences of eJockey-3 expression.

### ORF1p and expression in cis promote nuclear and centromeric localization of ORF2p

To determine how each Jockey-3 protein contributes to the centromeric localization observed for the full-length element, we generated constructs expressing ORF1-V5 or ORF2-FLAG individually under the UASz promoter (Fig. 4A). We confirmed transgene RNA expression by RT-qPCR (Fig. S4) and examined protein localization in larval brains following induction with elav-GAL4, using IF for the epitope tags and CENP-A. We found that 82% of ORF1-V5 foci localized to the nucleus, compared with 11% of ORF2-FLAG foci (P < 0.0001; Fig. 4B-C).

**Figure 4.**
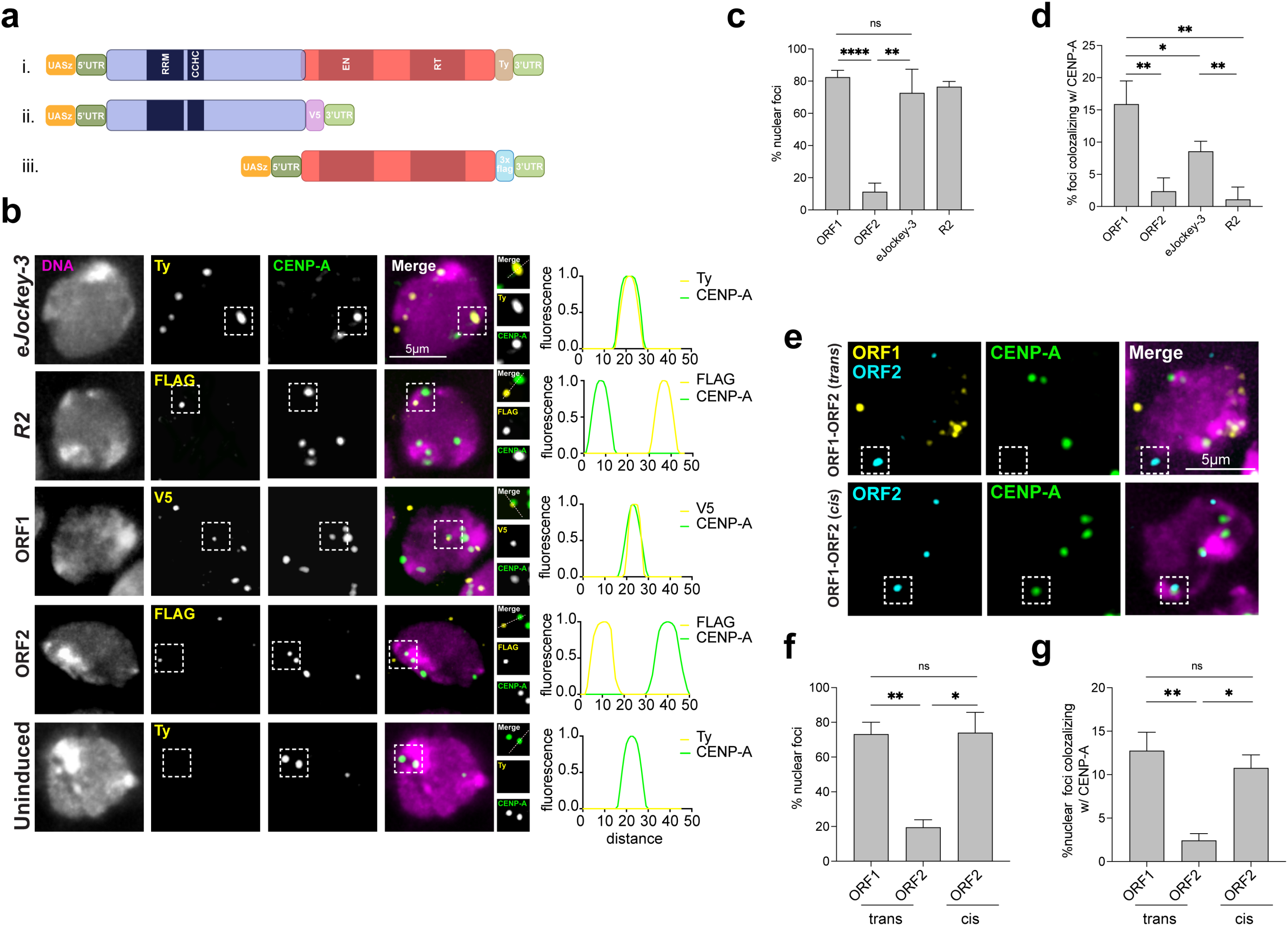
ORF1p and expression in cis promote nuclear and centromeric localization of ORF2p a) Schematics of full-length eJockey-3-Ty (i), ORF1-V5 (ii) and ORF2-FLAG (iii) constructs, showing the UASz promoter, 5[ and 3[ untranslated regions (UTRs), predicted protein domains and in-frame epitope tags. The full-length construct retains the overlapping ORF1–ORF2 arrangement and carries a C-terminal Ty tag on ORF2p; the other constructs express ORF1-V5 or ORF2-FLAG individually. b) Representative immunofluorescence images of third-instar male larval brain monolayers expressing eJockey-3-Ty, R2-FLAG, ORF1-V5 or ORF2-FLAG under elav-GAL4. Uninduced controls were examined for all constructs; the uninduced eJockey-3-Ty control is shown. Epitope signals are shown in yellow, CENP-A in green and DNA stained with DAPI in magenta. Individual channels are shown in grayscale. Dashed boxes indicate regions enlarged in the insets; fluorescence profiles along the indicated lines are shown to the right. c) Percentage of epitope foci located within the nucleus in brains expressing the indicated constructs. Bars show mean ± SD (N = 3 brains per genotype; n = 127 cells per brain). **** P < 0.0001, ** P < 0.01, unpaired t-test. d) Percentage of nuclear epitope foci colocalizing with CENP-A in brains expressing the indicated constructs. Bars show mean ± SD (N = 3 brains per genotype; n = 86 cells per brain). ** P < 0.01, * P < 0.05, unpaired t-test. e) Representative immunofluorescence images of third-instar male larval brain monolayers co-expressing ORF1-V5 and ORF2-FLAG from separate transgenes (trans), or expressing ORF1 and ORF2p-Ty from the full-length eJockey-3-Ty construct (cis), under elav-GAL4. ORF1-V5 is shown in yellow (trans only), ORF2p in cyan, CENP-A in green and DNA stained with DAPI in magenta. ORF2p is detected through FLAG in trans and Ty in cis. Dashed boxes highlight the ORF2p foci illustrated in the comparison. f) Percentage of foci located within the nucleus for ORF1p in trans and ORF2p in trans or cis. Bars show mean ± SD (N = 3 brains per genotype; n = 92 cells per brain). **P < 0.01, *P < 0.05, paired t-test. g) Percentage of nuclear foci colocalizing with CENP-A for ORF1p in trans and ORF2p in trans or cis. Bars show mean ± SD (N = 3 brains per genotype; n = 73 cells per brain). **P < 0.01, *P < 0.05, paired t-test.

When expressed from the full-length eJockey-3-Ty construct, ORF2p showed substantially greater nuclear localization than when expressed alone (73% vs. 11%; P = 0.0025; Fig. 4C). The nuclear localization frequency of ORF2p expressed from the full-length element was similar to that of ORF1-V5 (73% versus 82%; P = 0.3320). These observations suggest that expression in the context of the full-length element promotes ORF2p nuclear localization. A similar role in promoting ORF2p nuclear localization has been proposed for ORF1p of the telomere-specific retroelement SART1 in Bombyx mori^51^.

ORF1-V5 also showed preferential centromeric localization: 15% of its nuclear foci colocalized with CENP-A, compared with 1% of R2-FLAG foci (P = 0.0033; Fig. 4B and D). This proportion was higher than that observed for ORF2p expressed from the full-length eJockey-3-Ty construct (15 versus 8.5%, P=0.0318; Fig 4D). These findings establish that ORF1p exhibits a centromeric localization bias when expressed individually.

In the full-length eJockey-3 construct, ORF1 and ORF2 are expressed from the same transcript. In mammalian LINE-1, ORF1p and ORF2p preferentially promote retrotransposition of the RNA from which they were translated, a phenomenon termed cis preference^41,52^. We therefore asked whether expression from the same transcript contributes to efficient nuclear and centromeric localization of Jockey-3 ORF2p. To test this, we co-expressed ORF1-V5 and ORF2-FLAG in trans from separate transgenes inserted at distinct genomic loci.

When ORF1p and ORF2p were co-expressed in trans, 18% of ORF2p foci localized to the nucleus, compared with 73% when the proteins were expressed in cis from the same transcript (P=0.0214; Fig. 4E-F). Among nuclear ORF2p foci, 2% colocalized with CENP-A under trans-expression conditions, compared with 8.5% under cis-expression conditions (P = 0.0318; Fig 4G). These findings indicate that expression of both ORFs from the same transcript promotes both nuclear localization of ORF2p and its association with centromeres.

### An ORF1p-derived sequence promotes nuclear localization and confers centromeric enrichment

When expressed individually, ORF1p exhibited robust nuclear localization, whereas ORF2p remained predominantly cytoplasmic (Fig. 4B-C). ORF1p contains a predicted nuclear localization signal (NLS) near its N-terminus (amino acids 76-85), within a region conserved across the simulans clade (Fig. 5A).

**Figure 5.**
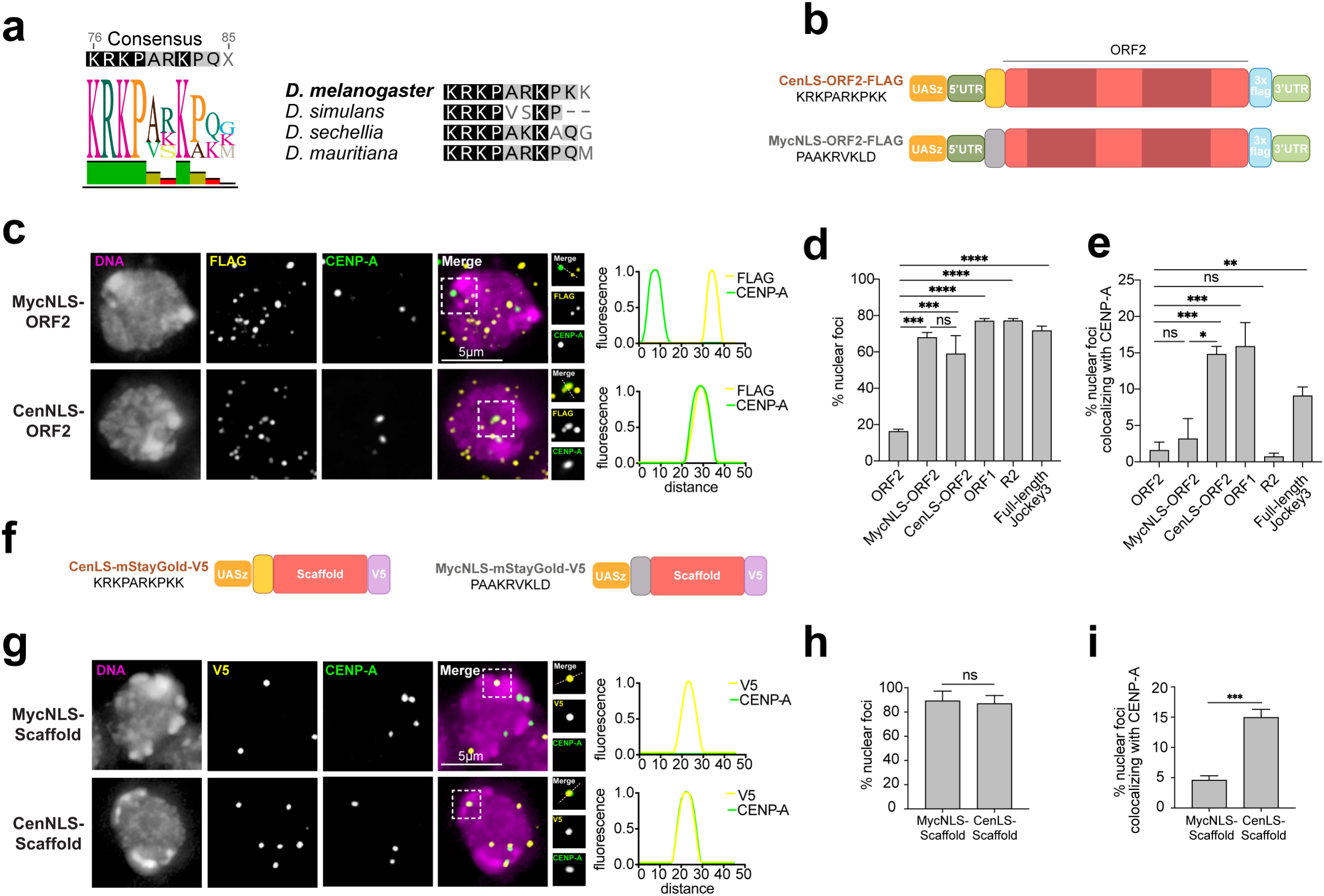
An ORF1p-derived sequence promotes nuclear localization and confers centromeric enrichment a) Alignment of the ORF1p centromeric localization sequence (CenLS; amino acids 76–85 in D. melanogaster) from D. melanogaster, D. simulans, D. sechellia, and D. mauritiana. The consensus sequence is shown above the sequence logo, which depicts residue conservation. b) Schematics of UASz-inducible CenLS–ORF2–FLAG and MycNLS–ORF2–FLAG constructs. Each contains an N-terminal localization sequence and a C-terminal 3×FLAG tag. The localization sequences are shown alongside the constructs. c) Immunofluorescence for FLAG (yellow) and CENP-A (green) in third-instar larval brain tissue monolayers expressing MycNLS–ORF2–FLAG or CenLS–ORF2–FLAG under elav-GAL4 control. DNA is stained with DAPI (magenta). Individual channels are shown in grayscale. Dashed boxes indicate regions enlarged in the insets; fluorescence profiles along the indicated lines are shown to the right. d) Percentage of epitope foci located within the nucleus for the indicated constructs. The full-length eJockey-3 construct is detected through its ORF2p-Ty tag. Bars show mean ± SD (N = 3 brains per genotype; n = 106 cells per brain). **** P < 0.0001, *** P < 0.001 (unpaired t-test). e) Percentage of nuclear epitope foci colocalizing with CENP-A for the indicated constructs. Bars show mean ± SD (N = 3 brains per genotype; n = 73 cells per brain). *** P < 0.001, ** P < 0.01, * P < 0.05 (unpaired t-test). f) Schematics of CenLS–mStayGold–V5 and MycNLS–mStayGold–V5 constructs, containing an N-terminal localization sequence, an mStayGold scaffold, and a C-terminal V5 tag. These constructs are abbreviated as CenLS–scaffold and MycNLS–scaffold in H–I. g) Immunofluorescence for V5 (yellow) and CENP-A (green) in third-instar larval brain tissue monolayers expressing the indicated scaffold constructs under elav-GAL4 control. DNA is stained with DAPI (magenta). Individual channels are shown in grayscale. Dashed boxes indicate regions enlarged in the insets; fluorescence profiles along the indicated lines are shown to the right. h) Percentage of scaffold foci located within the nucleus. Bars show mean ± SD (N = 3 brains per genotype; n = 96 cells per brain). ns, not significant (unpaired t-test). i) Percentage of nuclear scaffold foci colocalizing with CENP-A. Bars show mean ± SD (N = 3 brains per genotype; n = 71 cells per brain). *** P < 0.001 (unpaired t-test).

Because ORF2p lacks a predicted NLS, we asked whether its limited centromeric localization simply reflects poor nuclear access.

To test whether nuclear entry is sufficient for ORF2p to localize to centromeres, we generated UASz-inducible constructs carrying either a generic NLS derived from the Myc gene^53^ or the predicted ten-amino-acid NLS from ORF1p fused to the N-terminus of ORF2p, with a C-terminal 3xFLAG tag for detection (Fig. 5B; Fig. S5). Following induction with elav-GAL4 in larval brains, we quantified the nuclear and centromeric localization of both fusion proteins alongside ORF1p, unmodified ORF2p, ORF2p expressed from the full-length element, and R2 (Fig. 5C-E).

Addition of either NLS increased ORF2p nuclear localization relative to unmodified ORF2p (Fig. 5C-D). The proportion of nuclear foci was 68% for ORF2p fused to the Myc-derived NLS and 59% for ORF2p fused to the ORF1p-derived sequence, with no statistically significant difference between the two fusions (P = 0.2546). These results indicate that either sequence can promote ORF2p nuclear localization.

In contrast, the two fusions differed in centromeric localization. For ORF2p fused to the ORF1p-derived sequence, 15% of nuclear foci colocalized with CENP-A, compared with 3% for ORF2 fused to the Myc-NLS (P = 0.0103; Fig. 5E). Thus, the ORF1p-derived sequence confers centromeric enrichment beyond simply promoting nuclear localization. We therefore designate this ten-amino-acid region the Centromeric Localization Sequence (CenLS) and refer to the fusion proteins as CenLS-ORF2-FLAG and MycNLS-ORF2-FLAG.

To test whether the CenLS can confer centromeric enrichment on a heterologous protein, we fused either CenLS or the Myc-derived NLS to the N-terminus of an mStayGold scaffold containing a C-terminal V5 tag (Fig. 5F). Following induction with elav-GAL4 in larval brains (Fig. 5G), the proportion of nuclear foci was 86.9% for CenLS-mStayGold-V5 and 89.3% for MycNLS-mStayGold-V5, with no statistically significant difference between the constructs (P = 0.7188; Fig. 5H). In contrast, 15% of nuclear CenLS-mStayGold-V5 foci colocalized with CENP-A, compared with 4.5% of Myc-NLS-mStayGold-V5 foci (P = 0.0003; Fig 5I). These results establish that CenLS is sufficient to confer centromeric enrichment on a heterologous scaffold.

### ORF1p forms nuclear foci predominantly during interphase

Our analyses of ORF1p and ORF2p localization focused primarily on interphase cells. To determine whether ORF1p distribution varies with cell-cycle stage, we used H3S10p staining to distinguish mitotic from interphase cells (Fig. 6A). Within each group, we determined the percentage of cells with at least one ORF1-V5 focus overlapping DAPI-stained DNA. This percentage was 85.4% in H3S10p-negative cells, compared with 1.7% in H3S10p-positive cells (P = 0.0029; Fig. 6B). Thus, ORF1-V5 foci overlapped DAPI-stained DNA more frequently in interphase than in mitosis.

**Figure 6.**
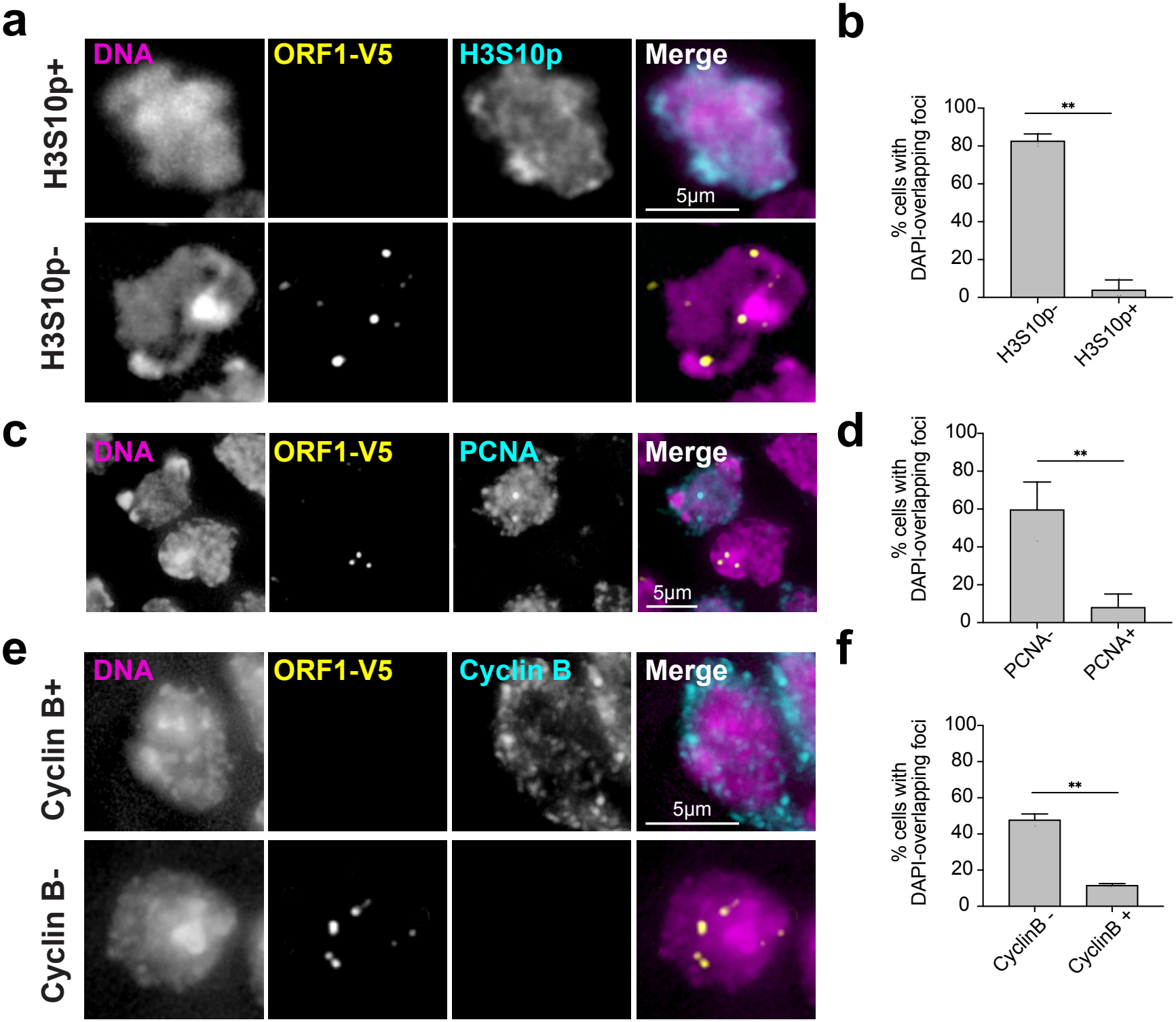
ORF1p forms nuclear foci predominantly during interphase a) Immunofluorescence for ORF1-V5 (yellow) and H3S10p (cyan) in third-instar larval brain tissue monolayers expressing ORF1-V5 under elav-GAL4 control. Representative H3S10p-positive and H3S10p-negative cells are shown. DNA is stained with DAPI (magenta); individual channels are shown in grayscale. b) Percentage of H3S10p-negative and H3S10p-positive cells with at least one ORF1-V5 focus overlapping DAPI-stained DNA. Bars show mean ± SD (N = 3 brains; n = 127 total cells scored per brain). ** P < 0.01 (paired t-test). c) Immunofluorescence for ORF1-V5 (yellow) and PCNA (cyan) in third-instar larval brain tissue monolayers expressing ORF1-V5 under elav-GAL4 control. DNA is stained with DAPI (magenta); individual channels are shown in grayscale. d) Percentage of PCNA-negative and PCNA-positive cells with at least one ORF1-V5 focus overlapping DAPI-stained DNA. Bars show mean ± SD (N = 3 brains; n = 118 total cells scored per brain). ** P < 0.01 (paired t-test). e) Immunofluorescence for ORF1-V5 (yellow) and Cyclin B (cyan) in third-instar larval brain tissue monolayers expressing ORF1-V5 under elav-GAL4 control. Representative Cyclin B-positive and Cyclin B-negative cells are shown. DNA is stained with DAPI (magenta); individual channels are shown in grayscale. f) Percentage of Cyclin B-negative and Cyclin B-positive cells with at least one ORF1-V5 focus overlapping DAPI-stained DNA. Bars show mean ± SD (N = 3 brains; n = 112 total cells scored per brain). ** P < 0.01, paired t-test. For B, D and F, percentages were calculated separately within each marker-positive and marker-negative population, using all cells scored in that category as the denominator. Cells without detectable ORF1-V5 foci and cells with exclusively cytoplasmic foci were scored as negative.

A similar pattern was observed for ORF2p-Ty expressed from the full-length eJockey-3 element and for R2-FLAG. For both proteins, the proportion of cells with foci overlapping DAPI-stained DNA was substantially higher in H3S10p-negative than H3S10p-positive cells (P = 0.0030 & 0.0041 for ORF2p-Ty and R2-FLAG respectively; Fig. S6A-C).

To assess whether ORF1-V5 localization differs during S-phase, we stained larval brains for ORF1-V5 and the S-phase marker PCNA^54^ (Fig. 6C). We found that 61% of PCNA-negative cells had at least one focus overlapping DAPI-stained DNA, compared with 6% of PCNA-positive cells (P = 0.0080; Fig. 6D).

To further narrow the cell-cycle window associated with ORF1p nuclear localization, we co-stained larval brains for ORF1-V5 and the G2/M marker Cyclin B (Fig. 6E). Among cells with detectable ORF1-V5 foci, 48% of Cyclin B-negative cells had at least one focus overlapping DAPI-stained DNA, compared with 11% of Cyclin B-positive cells (P = 0.0021; Fig 6F). Together the H3S10p, PCNA, and Cyclin B comparisons suggest that ORF1p nuclear localization is favored during G1, although these experiments do not directly establish the cell-cycle stage of the cells containing nuclear foci.

### Jockey-3 ORF1p associates with centromeric chromatin

To test whether the centromeric localization of ORF1p observed by IF reflects an association with centromeric chromatin, we performed CUT&Tag^55^ using antibodies against V5 and CENP-A in larval brains expressing ORF1-V5 under the control of elav-GAL4. Because centromeric regions are highly repetitive and prone to ambiguous read mapping, we generated a genome-wide database of unique 21-mers to filter reads before peak calling, retaining uniquely mappable reads for analysis.

To quantify ORF1-V5 enrichment, we analyzed the genomic distribution of high-confidence peaks identified using SEACR peak calling^56^. The distribution of peaks at the centromere contigs shows clear overlap between ORF1-V5 and CENP-A peaks (Fig. 7A) while no peaks were called in V5 CUT&Tag libraries from uninduced ORF1-V5 brains.

**Figure 7.**
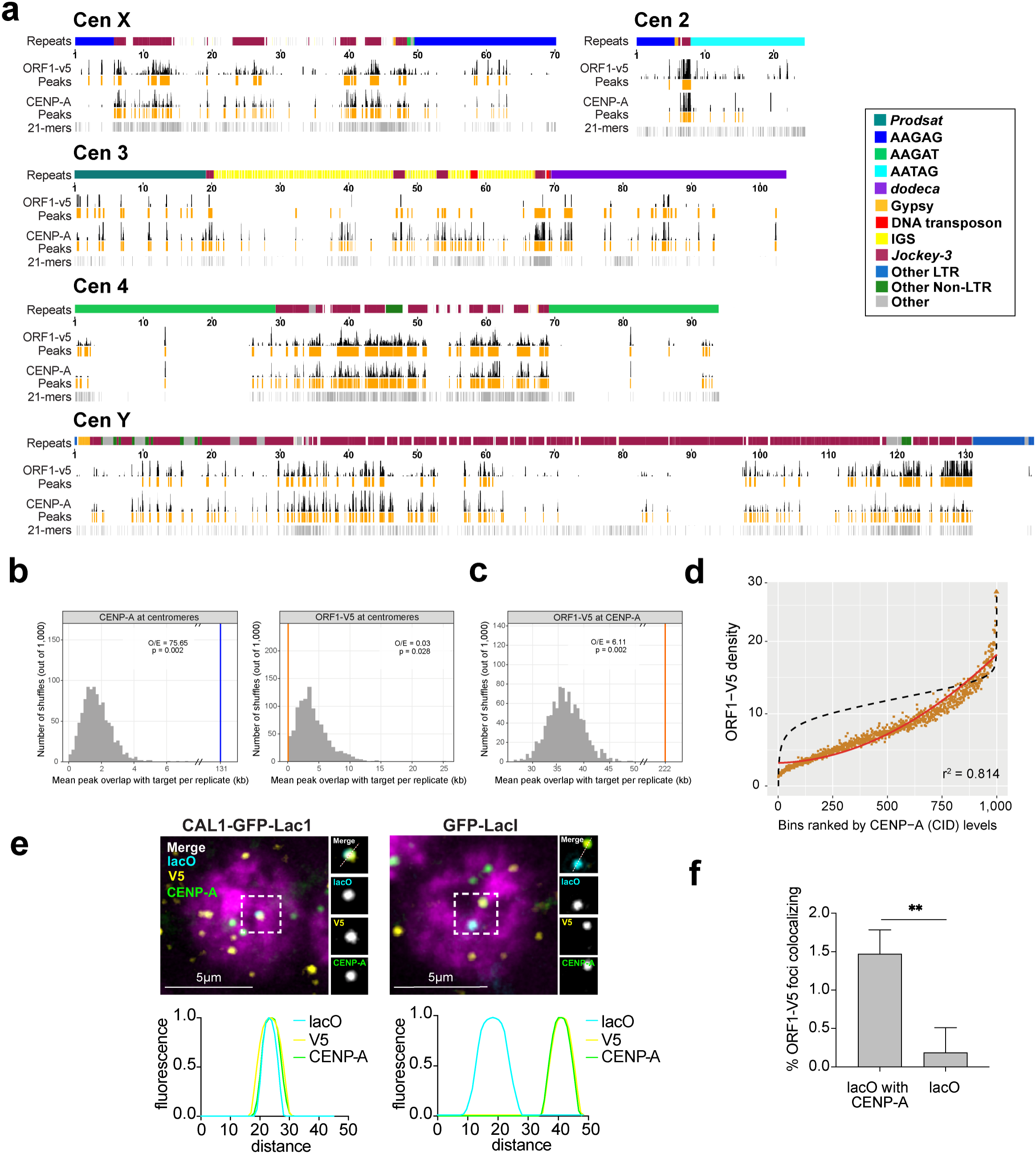
ORF1p is associated with centromeric chromatin a) Genome viewer showing CUT&Tag signals from 3^rd^ instar larval brains across all D. melanogaster centromeres. Top tracks show the ORF1p or CENP-A enrichment in grey. The color-coded track displays annotated repeats (details in figure). SEACR peaks for CUT&Tag data are shown below in orange. The unique 21-mer track highlights regions of sequence specificity. b) Permutation test of CENP-A peaks at the centromere (observed/expected = 75.65, P = 0.002, left) and ORF1-V5 peaks at the centromere (observed/expected = 0.03, P = 0.028, right) in induced larval brains. Grey histograms show the distribution of mean peak overlap across three libraries from 1,000 random shuffles within uniquely mappable regions. Colored lines indicate the observed mean overlap. c) Permutation test of ORF1-V5 peaks against CENP-A peaks present in at least two libraries (Observed/expected = 6.11, p = 0.002) as described for b). d) Mean ORF1-V5 density across 1,000 equal-sized groups of 500-bp genomic bins ranked by CENP-A density. Red line is a quadratic fit (r² = 0.814). Dashed line is rescaled log2 CENP-A density (y-axis does not apply). Triangles are groups exceeding the y-axis limit. Spearman ρ = 0.62 across individual bins. e) Bar graph showing centromeric and non-centromeric ORF1-V5 peak intensity when overlapping with CENP-A peaks (N=3 libraries). * P < 0.05, paired t-test. f) Representative images of larval brain nuclei expressing ORF1-V5 and either CAL1-GFP-LacI or GFP-LacI. lacO arrays were detected by FISH (cyan), and ORF1-V5 (yellow) and CENP-A (green) by immunofluorescence. Dashed boxes indicate regions shown in the enlarged single-channel images. Fluorescence intensity profiles show colocalization of lacO, ORF1-V5, and CENP-A signals at an ectopic centromere in the CAL1-GFP-LacI condition. g) Percentage of nuclear ORF1-V5 foci colocalizing with lacO arrays containing or lacking detectable CENP-A in larval brains expressing CAL1-GFP-LacI. The GFP-LacI control shown in E lacked detectable CENP-A at lacO arrays and was not included in this quantification. Both bars represent the CAL1-GFP-LacI condition. Bars show mean ± SD (N = 3 brains; n = 67 cells per brain). ** P < 0.01, paired t-test.

To determine whether ORF1-V5 is enriched at centromeres more than expected by chance, we took the top 1% of peaks identified by SEACR from each replicate and randomly repositioned them 1,000 times within uniquely mappable DNA, preserving peak widths. We then compared the observed overlap with the five centromere contigs with this random distribution. We performed the same analysis for CENP-A, which was strongly enriched at centromeres in all three replicates, as expected (Fig. 7B, left panel), with observed overlap exceeding the random expectation 75.65-fold (P = 0.002). In contrast, ORF1-V5 peaks showed no enrichment at centromeres (observed/expected = 0.03, P = 0.028) (Fig. 7B, right panel).

### Thus, although CENP-A is concentrated at centromeres, the strongest ORF1-V5 peaks are not.

Although centromeres contain the highest CENP-A occupancy, CENP-A nucleosomes are also found throughout the chromosome arms^32^. We therefore wondered if ORF1-V5 associates with CENP-A chromatin independently of its centromeric localization. CENP-A CUT&Tag signal measured in 500-bp bins was highly correlated across three replicates at centromeres (ρ = 0.70–0.97) and less strongly correlated at non-centromeric regions (ρ = 0.34–0.61; Fig. S7A). In contrast, the reproducibility of ORF1-V5 signal was comparable between centromeric (ρ = 0.53–0.74) and non-centromeric (ρ = 0.46–0.68) regions (Fig. S7B).

Despite CENP-A’s variable distribution outside of centromeres, we were able to identify reproducible CENP-A peaks as regions anywhere in the genome called in at least two of the three CENP-A replicates (1,868 regions spanning 1.16 Mb in total). We found that ORF1-V5 showed 6.11-fold more overlap with CENP-A regions than expected by chance (P = 0.002; Fig. 7C). These results indicate that ORF1-V5 is strongly associated with CENP-A chromatin, irrespective of its location.

To test whether this relationship extends beyond peaks to genome-wide signal, we ranked 246,709 genomic bins by CENP-A density, pooled across replicates, and divided them into 1,000 equal-sized groups (Fig. 7D). Mean ORF1-V5 density increased steadily with CENP-A rank, with a quadratic fit explaining 81% of the variance among group means. Together, these analyses indicate that ORF1-V5 enrichment mirrors that of CENP-A across the genome.

As a parallel approach to determine whether ORF1p can associate with centromeric chromatin independently of native centromeric DNA sequences, we used an ectopic centromere system in which recruitment of CAL1-GFP-LacI to a lacO array induces local CENP-A deposition at a non-centromeric genomic locus^5^. We co-expressed ORF1-V5 with this system in larval brains and identified ectopic centromeres by colocalization of CENP-A IF and lacO FISH signals (Fig. 7E). In brains expressing CAL1-GFP-LacI, 1.47% of ORF1-V5 foci colocalized with lacO arrays containing CENP-A, compared with 0.17% at arrays lacking detectable CENP-A (P = 0.0078; Fig 7F). No ORF1-V5 colocalization with lacO arrays was observed in the GFP-LacI control, in which the array lacked detectable CENP-A (Fig.7E). Because ectopic centromeres form at an integrated artificial lacO array lacking endogenous centromeric repeats, these findings indicate that ORF1p recruitment does not require native centromeric DNA sequences.

Collectively, our genomic and cytological analyses demonstrate that ORF1-V5 is enriched at CENP-A chromatin irrespective of its genomic location.

## Discussion

In this study, we identify ORF1p as a key element-encoded protein mediating Jockey-3 recruitment to centromeric chromatin. A ten-amino-acid sequence within ORF1p, CenLS, is sufficient to promote nuclear localization and centromeric enrichment of ORF2p and a heterologous protein. Chromatin profiling and recruitment to experimentally induced ectopic centromeres further support association of ORF1p with CENP-A chromatin independently of native centromeric DNA sequences (Fig. 8). These findings suggest that association with CENP-A-containing chromatin could allow Jockey-3 to maintain access to centromeres despite rapid turnover of their underlying DNA sequences.

**Figure 8.**
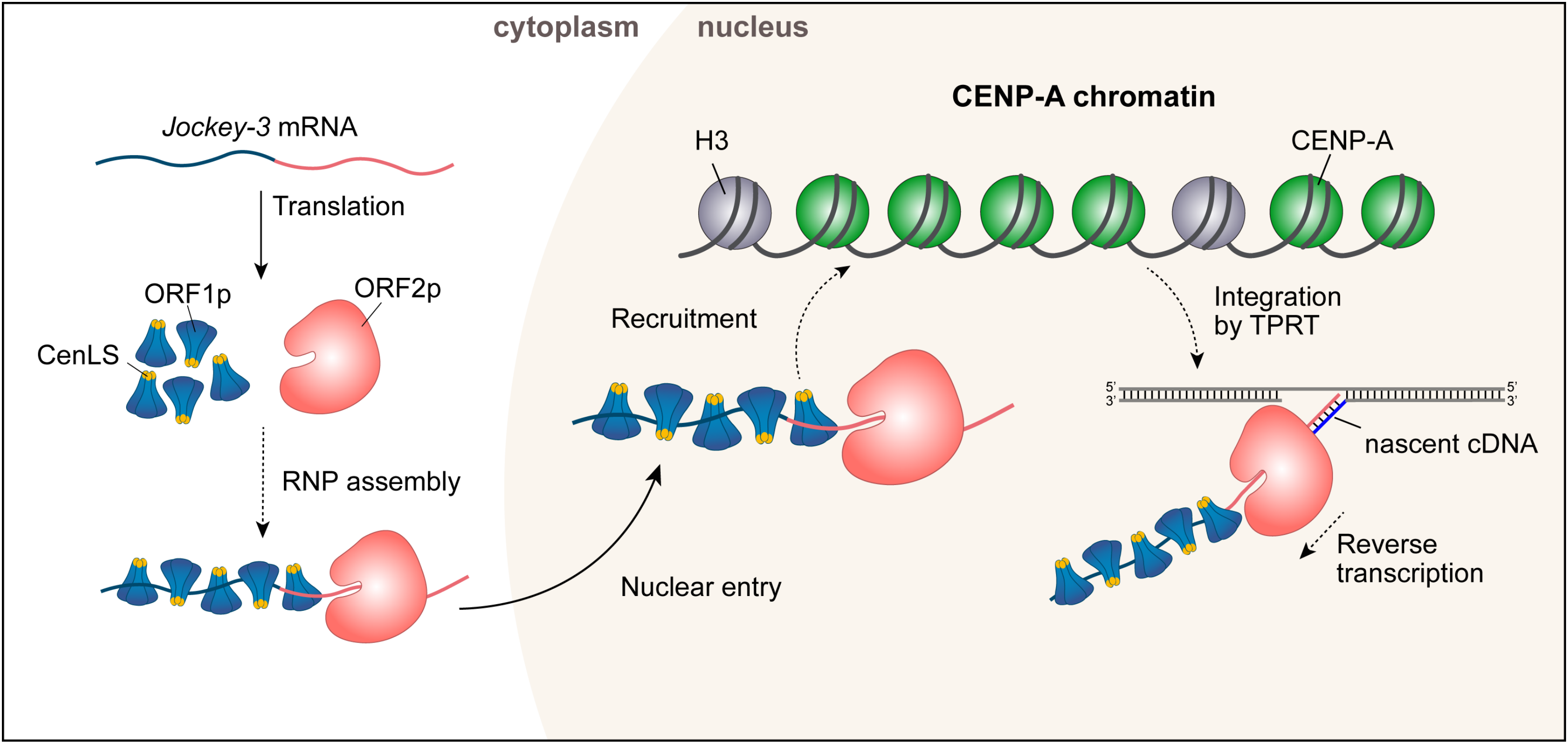
Model for ORF1p-mediated recruitment of Jockey-3 to CENP-A chromatin. ORF1p (blue) and ORF2p (coral) are translated from a shared Jockey-3 RNA and proposed to assemble with that RNA into a ribonucleoprotein (RNP) complex. The ORF1p centromeric localization sequence (CenLS; gold) promotes nuclear localization and centromeric enrichment. Expression of both ORFs from the same transcript favors efficient nuclear and centromeric localization of ORF2p. The proposed complex is recruited to CENP-A-containing chromatin, where CENP-A nucleosomes (green) are interspersed with H3 nucleosomes (gray). The molecular interaction underlying recruitment remains unknown. The proposed target-primed reverse transcription (TPRT) intermediate illustrates extension of a nicked genomic DNA strand by ORF2p, using the element’s RNA as a template to synthesize nascent cDNA (bright blue). Dotted arrows indicate proposed steps. Protein shapes and stoichiometry are illustrative.

The role of CenLS in Jockey-3 recruitment parallels the contribution of integrase to integration-site selection in the Arabidopsis LTR retroelement Tal1. Substitutions within the C-terminal region of its integrase alter the contrasting integration preferences of Tal1 and its close relative EVADE for centromeric and gene-rich regions^35^. In Jockey-3, the sequence that confers centromeric enrichment resides in ORF1p, separately from the endonuclease and reverse-transcriptase domains encoded by ORF2. Comparison with a generic NLS indicates that this enrichment is not simply a consequence of nuclear access. Transfer to a heterologous protein further shows that the localization activity can function outside the element’s native protein context. Different retroelement classes may therefore use distinct proteins to promote association with CENP-A-containing chromatin, although recruitment has not yet been linked directly to integration-site selection for Jockey-3.

ORF1p could associate with CENP-A chromatin through direct recognition of CENP-A nucleosomes or interactions with associated proteins, locally retained RNA, or neighboring H3 nucleosomes and their modifications. Similarly, although Tal1 integration is targeted toward CENH3-containing chromatin, a direct interaction between its integrase and CENH3 has not been demonstrated, and interactions with kinetochore components have been proposed as an alternative^35^. In our ectopic-centromere system, CAL1-mediated centromere assembly recruits centromeric and kinetochore proteins, providing potential binding partners for ORF1p^5,57^. ORF1p’s two putative RNA-binding domains, an RRM and a CCHC zinc-knuckle, also make RNA-mediated association a possibility. Recruitment to artificial centromeres argues against a requirement for native centromeric repeats at the recruitment site but does not exclude a contribution from RNA. CAL1-mediated centromere assembly involves FACT-dependent transcription of sequences adjacent to the lacO array in S2 cells, and lacO-derived transcripts accumulate at ectopic centromeres in vivo^5,32,58^. Whether CenLS mediates any of these interactions, and whether it is required for recruitment of full-length ORF1p, remain unknown.

Connecting these interactions to transposition also requires distinguishing the distribution of ORF1p from that of a functional transposition complex. Our genome-wide measurements followed individually expressed ORF1-V5; we did not map ORF2p across the genome. Consequently, the broad association of ORF1p with CENP-A cannot yet be assumed to describe the distribution of catalytically active complexes. The greater nuclear and centromeric localization of ORF2p when both proteins are expressed from the same transcript suggests that their expression context helps couple ORF2p to ORF1p localization.

Establishing where the two proteins and their mRNA coincide will therefore be important for connecting chromatin association to element activity.

Our localization experiments were performed in larval brain cells, whereas transmission of new insertions across generations depends on transposition in the germ line. Previous analyses found that recent Jockey-3 insertions frequently overlap CENP-A domains, including many outside centromeres, whereas older CENP-A-associated copies are disproportionately centromeric^32^. This pattern could reflect differences in the persistence of centromeric and non-centromeric CENP-A domains. In human cells, non-centromeric CENP-A deposited in early G1 is removed during DNA replication, whereas centromeric CENP-A is retained^59^. The lower reproducibility of non-centromeric CENP-A profiles between samples is consistent with variable occupancy at these sites, although it does not establish that individual sites gain or lose CENP-A over time. If recruitment to CENP-A chromatin also occurs in germ cells and biases integration, persistent centromeric domains could provide recurrent opportunities for insertion, whereas changes in non-centromeric occupancy could distribute those opportunities among different loci. An insertion could remain in the genome after its associated CENP-A domain disappears, changing the relationship between insertion age and CENP-A occupancy without requiring loss of the insertion itself. These processes could favor long-term centromeric enrichment even if initial targeting were broader.

Selection against deleterious insertions could further reinforce this distribution if insertions outside centromeres are less well tolerated.

Cell-cycle regulation could further influence when these chromatin environments are accessible to Jockey-3. Our cell-cycle marker comparisons suggest that ORF1p nuclear localization is favored during G1, although they do not directly assign the stage of individual ORF1p-positive cells. CENP-A assembly in Drosophila larval brain cells occurs during telophase and G1, potentially creating a window in which ORF1p encounters newly assembled chromatin^60^. However, nuclear entry, chromatin association, and integration may occur at distinct stages. In dividing human cells, LINE-1 gains nuclear access during mitosis, consistent with entry upon nuclear-envelope breakdown, whereas retrotransposition peaks during the following S phase, when ORF2p associates with chromatin and replication factors^61^. In our experiments, the proportion of cells with ORF1p foci overlapping DNA was substantially lower in the PCNA-positive population, but these measurements followed ORF1p rather than the catalytic protein ORF2p and therefore do not exclude integration during S phase. One possibility is that ORF1p contributes to initial recruitment but subsequently dissociates, while ORF2p and the element RNA remain associated with chromatin. A separation between ORF1p localization and subsequent ORF2p activity has been proposed for LINE-1^61^. Thus, ORF1p foci may mark an earlier recruitment step rather than the timing of integration itself.

Association with CENP-A chromatin could benefit Jockey-3 by increasing access to an environment compatible with continued expression. Full-length Jockey-3 copies associated with CENP-A chromatin are more highly transcribed than copies elsewhere, including at non-centromeric sites³². Transcription from an insertion could also facilitate chromatin remodeling and CENP-A assembly, but any potential benefit to the host must be considered alongside the costs of element activity. The DNA damage and developmental defects following eJockey-3 induction show that increased activity can be detrimental, and AZT suppression implicates reverse-transcriptase activity in the viability defect. These phenotypes do not establish whether the damage arises from completed insertions or whether centromeric damage causes the developmental consequences.

Insertion into a CENP-A domain could itself alter the organization or maintenance of that domain. Expansion of the underlying DNA, changes in local transcription, or recruitment of silencing machinery could interrupt CENP-A occupancy and favor redistribution to neighboring sequences. This possibility connects retroelement activity to the balance between sequence remodeling and epigenetic maintenance that governs centromere position^62^. In maize, reconstructions based on the ages and positions of centromeric and non-centromeric retrotransposons support a model in which successive waves of insertion contributed to expansion and local displacement of centromeric chromatin^24^. For Jockey-3, whether integration destabilizes an occupied domain or instead becomes accommodated within it remains unknown.

A distinct consequence of chromatin-directed recruitment would be the accumulation of retroelements at a new centromeric position after CENP-A has relocated. In maize, loss of centromeric satellite DNA preceded CENH3 relocation, and the newly occupied regions were subsequently colonized by the centromere-specific retrotransposon CR2^63^. Rapid repeat turnover and changes in centromeric position in the Drosophila melanogaster species subgroup provide a setting in which a similar process could operate. Satellite expansion in this group, together with degeneration of ORF2 in the centromere-associated Jockey-3 lineage in D. mauritiana and D. sechellia, suggests that continued retrotransposition may help counter the replacement of retroelements by satellites^8^. If recruitment to CENP-A chromatin guides integration, Jockey-3 could colonize newly established centromeric domains after CENP-A relocates. Our ectopic-centromere experiments establish that ORF1p can be recruited to a newly assembled centromeric environment, but do not establish that Jockey-3 creates, stabilizes, or relocates centromeres.

A key unresolved step in this model is whether recruitment biases integration. Increased eJockey-3 DNA copy number is consistent with retrotransposition, but ddPCR does not establish the genomic context of the additional copies. Likewise, centromeric enrichment of element proteins and DNA damage does not demonstrate preferential integration at centromeres. Testing this connection will require mapping new insertion junctions while accounting for unequal recovery across repetitive and uniquely mappable regions. These analyses remain challenging because available Drosophila melanogaster assemblies do not fully resolve centromeres and their surrounding repetitive regions, limiting confident assignment of insertion junctions^22,64^. Detection is further complicated by mosaicism, as individual new insertions may be present in only a small fraction of cells within pooled samples. Because our localization analyses used inducible transgenes, the extent and distribution of recruitment may differ under endogenous regulation. Our findings identify a mechanism for association with chromatin shared by centromeres of divergent sequence composition and provide a basis for testing how that association shapes integration-site selection and centromere evolution.

## Supporting information

CUT&Tag data table

Reagents table

## Acknowledgements

We thank Bo Reese and the University of Connecticut Center for Genome Innovation in the Institute for Systems Genomics for assistance with sequencing, Noah Reid and Adam Rork (Computational Biology Core, Institute for Systems Genomics), the University of Connecticut High-Performance Computing for computational support, Kami Ahmad for help with the CUT&Tag protocol, Emry Brannan, Savannah Hoyt, and Gabby Hartley for advice on data analysis and sequencing help, Jonathan Nelson and Yukiko Yamashita for the R2 flies, Aoife Heslip for the Ty antibodies. Plasmids from the Drosophila Genomics Resource Center (supported by NIH grant 2P40OD010949) and stocks obtained from the Bloomington Drosophila Stock Center (NIH P40OD018537) were used in this study. We are grateful to members of the Mellone lab for discussion and suggestions and Lily Hanlon for help with drawing the model.

## Data availability

Code for CUT&Tag processing, downstream analyses, and figure generation is available on GitHub (release v2.0.0): https://github.com/MelloneLab/eJockey3-ORF1V5-CnT_v2/releases/tag/V2.0.0 The CUT&Tag data have been submitted to GEO.

## Methods

### Drosophila stocks and handling

Flies were reared on standard cornmeal, molasses, and yeast food (bdsc.indiana.edu) at 25 °C . Experiments on UAS/UASz/GAL4 fly lines were set up with GAL4 males and UAS-transgene virgin females. Viability assays were conducted using Act-GAL4/CyO::TM6b, Tb [T(2;3)TSTL] (translocation balancer) selecting against the tubby phenotype for expressing progeny. Fertility assays were conducted using MTD-GAL4 (Bloomington Stock #31777). Induced virgin females were isolated on yeast for 24 h before being introduced to males. Monolayer and mitotic tissue preparations were conducted using L3 larval brains from elav-GAL4/CyO::TM6b, Tb [T(2;3)TSTL] crosses selecting for non-tubby progeny.

Transgenic fly lines were balanced with selectable markers using IF/CyO; D/TM3,Ser (Bloomington Stock #7198) or IF/CyO::TM6b, Tb/D [T(2;3)TSTL] when needed. Wild type control experiments were conducted with OregonR (gift of A. Spradling). Retroelement control experiments were conducted on UAS-R2::FLAG (gift of J. Nelson). The transgenic eJockey-3 fly lines were generated using PhiC31-mediated integration of pUASz-transgene at attP landing sites by a commercial service (BestGene). These sites include attP30; 2L (ORF1-V5), attP40; 2L (eJockey-3), attP1; 2R (ORF2-FLAG, eJockey-3-Ty, MycORF2-FLAG, CenLSORF2-FLAG, Myc-mStayGold-V5, CenLS-mStayGold-V5), and attP2; 3L (ORF1-V5).

### Transformants were selected by mini-white expression

#### Plasmid cloning and transgenic fly generation

The eJockey-3 transgene was designed using a consensus sequence for endogenous centromeric G2/Jockey-3^8^. A 25-bp SNP barcode (5’-CCACTTATTTAACGTTTCACACAAA-3’) was included in the 3’ UTR allowing eJockey-3 to be uniquely identifiable in downstream assays. eJockey-3 was synthesized as two HiFi gBlocks (Integrated DNA Technologies), with 25-bp homology arms allowing for Gibson Assembly into pUASz1.0 at the KpnI cut site. The NEBuilder HiFi DNA Assembly kit was used to create the UASz-eJockey-3 plasmid following the manufacturer’s instructions.

The pUASz-eJockey-3 plasmid was used as a PCR template for subsequent construct designs. The ORF1-V5, ORF2-FLAG, and eJockey-3-Ty constructs were generated via two-step PCR using primer sets that added the appropriate epitope tags and homology arms. The PCRs were integrated in the UASz construct by the NEBuilder HiFi DNA Assembly kit as per the manufacturer’s instructions.

The ORF1 NLS was identified using NLStradamus. For the Myc-ORF2 and CenLS-ORF2 constructs, HiFi gBlocks were generated from IDT containing epitope tags and homology arms with the NLS sequences at the very N-terminus after the first methionine.

All plasmids were confirmed by whole-plasmid sequencing (Eurofins) before being sent to BestGene for injection and PhiC31-mediated integration. Positive transformants were selected using mini-white.

#### Progeny scoring

Ten female flies homozygous for UASz-eJockey-3 were crossed with seven males carrying Act5C-GAL4 balanced by TM6,Tb (tubby). Flies were allowed to mate for 24 h before being transferred to a new vial. Vials were incubated at 25 °C with eclosed flies being counted twice a day and removed. Progeny carrying Act5C-GAL4 driver (non-tubby) were clearly identifiable and reported as GAL4 positive while TM6,Tb-carrying (tubby) were reported as GAL4 negative. The reported eclosion percentages were determined by counting what percent of total pupae hatched into adults.

For viability assays with MTD-GAL4, five female flies carrying either MTD-GAL4/UAS-eJockey3 or homozygous for UAS-eJockey3 were crossed to five males with the following genotypes: 1) UAS-eJockey3; 2) OreR; or 3) MTD-GAL4. Flies were allowed to mate and lay for 10 days at 25 °C then hatched adults were counted as above. For the AZT experiments, the same crosses were set up on fly food supplemented with either 5μM AZT diluted in DMSO or DMSO only as described in Crawford et al., 2024^65^.

For eye-specific expression assays, ten female flies homozygous for UASz-eJockey-3 were crossed with seven males carrying ey-GAL4 balanced by CyO (curly wings) at 25 °C . Adult progeny expressing eJockey-3 non-curly under the control of ey-GAL4 (non-curly) were compared with uninduced progeny (curly) and the ey-GAL4 stock. Adult eyes were scored based on the extent of morphological disorganization and classified into three categories: normal (no disorganization), mildly affected (>0% to ≤50% disorganization), or severely affected (>50% disorganization). Fifteen adult flies were scored per cross, and the percentage of flies in each phenotypic category was calculated. Differences in phenotype distributions among genotypes were assessed using a chi-squared test.

#### Larval and ovary RNA extraction and RT-qPCR

The same crosses described above were repeated for each transgene. Ten male larval progeny (Act5C-GAL4) or ten female ovaries (MTD-GAL4) per genotype were homogenized in ice-cold PBS DEPC and preserved in 200 µl of RNA later (Sigma-Aldrich) at[−20 °C. PBS DEPC was added to the suspension and spun to pellet the tissue. The PBS/RNA later was removed, and the suspension was lysed in 300 µl of TRIzol (Sigma-Aldrich) using a motorized pestle. RNA was extracted with Zymo Direct-zol RNA MiniPrep Kit according to manufacturer’s instructions. Samples were then treated with Turbo DNAse twice and then purified with the RNA Clean and Concentrator-5 Kit (Zymo Research) according to the manufacturer’s instructions. PCR and gel electrophoresis were used to ensure no DNA contamination was present. cDNA was prepared with iScript Reverse Transcription Supermix following the manufacturer’s instructions. qPCR was performed with iTaq Universal SYBR Green Supermix in 96-well plates and ran on a BioRad CFX96 Real-Time System. Relative quantity was calculated with the Pfaffl method^66^. eJockey-3 was amplified with a primer set targeting the 3’ UTR with the reverse primer targeting the SNP barcode. Geneious Prime was used to test primer binding to ensure there would be no off-target amplification. Primer specificity for the eJockey-3 transgene was verified by PCR with positive (the isolated plasmid) and negative (OreR genomic DNA) controls. Primers for RP49 were used as a normalization control (Table S2). The qPCR program was as follows: 95 °C 3 min for initial denaturation followed by 40 qPCR cycles. Each cycle has denaturation at 95 °C for 10 s, annealing at 55 °C for 20 s and extension at 72 °C for 20 s.

#### Immunofluorescence on larval brains

Ten female flies homozygous for the desired transgene were crossed with seven males carrying elav-GAL4/CyO::TM6,Tb/+. Progeny carrying the elav-GAL4 driver (non-tubby) were clearly identifiable. Brains were dissected from third instar male larvae and immediately fixed in 3.7% formaldehyde, PBS for 5 min. Brains received four 5 min washes in PBS and were then incubated in 0.5 mL of 0.4% Dispase/Collagenase (Roche), PBS for 10 min at 37 °C. Individual brains were transferred to 4 μL drops of PBS on a siliconized coverslip and squashed onto a Superfrost Plus (VWR) slide using a pencil eraser tip first followed by a hand clamp. Slides were immersed in liquid nitrogen, and the coverslip was subsequently removed with a razor blade. Slides were then rehydrated in PBS for 5 min before three 5 min 1x PBST (0.1% Triton) washes. Slides were blocked in 1% BSA, PBST for 1 h, incubated with primaries overnight at 4 °C, washed three times in 1% BSA PBST for 5 min, and incubated with secondary antibodies at room temperature for 1 h. Slides were washed two times in PBST for 5 min, then once in PBS for 5 min, then mounted in SlowFade containing DAPI. For staining with S10PH3 in Fig. S6, brains were dissected in 0.7% NaCl then incubated in 1x colchicine at 25 °C for 1 hr and then in 0.5% sodium citrate solution for 8 min before squashing in PBS.

#### Fluorescence in situ hybridization on larval brains

Following IF, slides were post-fixed in 4xSSC, 3.7% formaldehyde for 6 min, followed by three 3 min washes in 4xSSC. Slides were washed once in 2xSSC, 0.1% Tween-20 (2xSSC-T) for 5 min, and once in 50% formamide, 2xSSC-T for 5 min. 4–40 pmol of each probe was resuspended in hybridization buffer (50% formamide, 2xSSC-T, 10% dextran sulfate, 0.8 μg/mL salmon sperm DNA). Probes and slides were denatured at 95 °C for 5 min and allowed to hybridize at 37 °C overnight. Slides were then washed once in 0.1xSSC at 37 °C for 10 min, followed by two 10 min washes in 0.1xSSC at room temperature. Slides were mounted using SlowFade (Thermo Scientific) with DAPI.

#### Imaging

All fluorescence images were acquired at 25 °C using an inverted DeltaVision Ultra microscope (Leica Microsystems) equipped with a sCMOS pco.edge detector camera. Slides were imaged using a 100×/1.40 NA oil objective (Olympus) with 0.2 µm z-stacks. Image acquisition was performed using the DeltaVision Ultra Image Acquisition and deconvolved for five cycles using the conservative algorithm with softWoRx (Applied Precision). Maximum intensity projections were generated from in-focus z-slices with softWoRx. A uniform intensity scale was applied to all images prior to export into Photoshop, which was used to create layers from channels and pseudocolor. All images were assembled into figures using Illustrator (Adobe). Images of adult fly eyes were obtained using a SteREO Discovery V12 stereomicroscope equipped with an Axiocam 506 color camera (Zeiss).

### Image analysis and focus scoring

Multiple non-overlapping fields of view were imaged for each brain, and nuclei were identified using DAPI staining. For localization and colocalization analyses, fluorescence signals were inspected manually through z-stacks. Foci were classified as nuclear based on overlap of >50% of the foci with DAPI-stained DNA. Uninduced controls were examined for the epitope-localization and colocalization analyses in Figs. 2F, 4–6, 7F, and S2C and displayed no detectable epitope signal Colocalization was scored when at least 50% of a focus overlapped the corresponding reference signal on the same Z. Manual inspection was complemented by the line-profile tool in softWoRx (Applied Precision). Fluorescence intensity profiles were generated using the Plot Profile tool in ImageJ/Fiji and plotted in GraphPad Prism. Each channel’s profile was normalized to a maximum intensity of 1.

### Quantification of DNA damage and mitotic index

For DNA-damage quantification (Fig. 1D), γH2Av foci overlapping DAPI-stained DNA were counted. The number of γH2Av foci per cell was calculated for each field by dividing the number of qualifying foci by the number of DAPI-positive nuclei.

For mitotic-index quantification (Fig. 1F), cells were scored as H3S10p-positive when H3S10p signal overlapped DAPI-stained DNA. H3S10p-positive nuclei were expressed as a percentage of all DAPI-positive nuclei in each field.

### Quantification of nuclear localization and colocalization

For nuclear-localization analyses (Fig. 4C, F and Fig. 5D, H), nuclear epitope foci were expressed as a percentage of the total number of scored nuclear and non-nuclear epitope foci for each brain.

For γH2Av colocalization analyses (Fig. 2B–C), nuclear γH2Av foci colocalizing with CENP-A or fibrillarin were expressed as a percentage of all scored nuclear γH2Av foci, calculated separately for each reference signal.

For epitope colocalization with CENP-A (Fig. 4D, G and Fig. 5E, I), nuclear epitope foci colocalizing with CENP-A were expressed as a percentage of all scored nuclear epitope foci. For epitope colocalization with CENP-A in Fig. 2F and with rDNA in Fig. S2C, colocalizing epitope foci were expressed as a percentage of nuclear foci. Counts were summed across the fields analyzed within each brain before calculating each percentage. Line plots were generated using ImageJ/FIJI software’s Plot Profile tool then graphed in Prism. The maximum intensity for each profile was set to 1 and normalized for each channel.

### Quantification of ORF1-V5, eJockey-3-Ty, and R2-FLAG localization relative to cell-cycle markers

For cell-cycle localization analyses (Fig. 6B, D, F and S6), cells containing detectable epitope signal were classified as positive or negative for H3S10p, PCNA, or Cyclin B. Within each marker-defined population, cells were scored as positive for DAPI-overlapping ORF1-V5, eJockey-3-Ty and R2-FLAG foci if they contained at least one epitope focus overlapping DAPI-stained DNA. Cells without detectable epitope foci or with exclusively cytoplasmic foci were scored as negative for this localization outcome, independently of their cell-cycle-marker status. For each brain, cells with DAPI-overlapping epitope foci were expressed as a percentage of all cells scored in the corresponding marker-defined population.

### Quantification of ORF1-V5 colocalization at lacO sites

The ectopic-centromere analysis (Fig. 7F) was performed in the induced ORF1-V5 CAL1-GFP-LacI genotype. Nuclear V5 foci were identified by overlap with DAPI-stained DNA. V5 foci colocalizing with lacO arrays containing or lacking detectable CENP-A were quantified separately within this genotype. Colocalization was scored as positive if at least 50% of a V5 focus overlapped the reference signal. Both categories, lacO with and without CENP-A, were scored in the CAL1-GFP-LacI condition. For each brain, the number of V5 foci in each category was expressed as a percentage of all scored nuclear V5 foci. Line plots were generated using ImageJ/FIJI software’s Plot Profile tool then graphed in Prism. The maximum intensity for each profile was set to 1 and normalized for each channel.

### Embryo collection

Embryos were collected from the crosses described in Fig. 3E. Crosses were kept in cages on grape juice agar plates containing a small amount of fresh yeast paste at 25 °C. Embryos from these collection plates were collected every 12 h and rinsed thoroughly with tap water followed by egg wash (0.7% NaCl made in DEPC treated water plus 0.05% Triton-X 100) in a mesh basket. Embryos were then dechorionated with 50% bleach for 1 min, rinsed thoroughly with tap water in a mesh basket, flash-frozen in liquid nitrogen, and stored at -80 °C. Frozen embryos were pulverized prior to downstream genomic DNA extraction for ddPCR.

For developmental staging, embryos were collected over three consecutive 12 hr periods. Following collection and dechorionation as described above, embryos were immediately fixed using 4% formaldehyde in PBS with an equal volume of heptane and agitated for 20 minutes. Embryos were subsequently devitellinized using methanol and agitation for 2 minutes. Embryos were then rehydrated in PBS-T for 5 minutes, followed by PBS for 5 minutes, and then stained with DAPI. Developmental stages were assigned based on embryonic morphology and nuclear organization.

### Droplet Digital PCR assay

Genomic DNA was extracted from approximately 1000 embryos using the DNeasy Blood & Tissue Kit (Qiagen) following the manufacturer’s instructions. DNA concentration was assessed via Qubit (Thermo Fisher Scientific). The primer set described for RT-qPCR was synthesized as FAM-conjugated for eJockey-3 and another primer set for CENP-C was synthesized conjugated to the fluorophore HEX. These primer sets allow for a duplexed copy number variation assay where CENP-C copy number behaves as a static internal control. The ddPCR assay was conducted based on the QX200 Droplet Digital PCR system procedures (BioRad). The ddPCR Supermix for Probes (no dUTP) was used at a final concentration of 1x with 250 nM each of FAM and HEX probes and 4 units of MspI per reaction for 50 ng of target DNA. The droplet emulsions were transferred from the BioRad microfluidic cartridge to a 96-well plate then sealed at 180 °C for 5 s with a pierceable foil heat seal. The PCR conditions were as follows: Enzyme activation at 95 °C for 10 min, then 40 PCR cycles. Each cycle has denaturation at 94 °C for 30 s, then annealing and extension at 60 °C for 1 min. The enzyme was deactivated at 98 °C for 10 min before an infinite 4 °C hold. Droplets were analyzed with the BioRad QX200 system using QuantaSoft Analysis Pro. Droplet plots were analyzed using the software’s algorithmic threshold and cluster assignment tools.

### Domain predictions for Jockey-3

Jockey-3 ORF1 and ORF2 protein sequences were analyzed separately for domain annotation. ORF2 was annotated using the EMBL-EBI HMMER^67^ and InterPro^68^ web servers to identify the endonuclease (EN) and reverse transcriptase (RT) domains and their amino acid boundaries. For ORF1, residues 111-250 were uploaded to the AlphaFold Server (AlphaFold 3)^69^ for protein structure prediction. The predicted structure was examined for the β1–α1–β2–β3–α2–β4 topology characteristic of RRM domains. The AlphaFold model was converted to PDB format using UCSF ChimeraX v1.10.1^70^ and submitted to the DALI^72^ server for hits with structural similarity against the Protein Data Bank (PDB). The downstream CCHC zinc-knuckle domain was identified by manual inspection of the ORF1 protein sequence for the canonical C-X₂-C-X₄-H-X₄-C motif^72^.

### CUT&Tag from larval brains

CUT&Tag was performed on third-instar larval brains from induced (elav-GAL4) and uninduced ORF1-V5 lines, following a modified version of the protocol described by Kaya-Okur et al. (2019)^55^. Each biological replicate was an independent CUT&Tag experiment performed on a different day using a separate pool of larval brains and an independently prepared library.

Concanavalin A-coated magnetic beads (EpiCypher; 3.4 µl per reaction) were transferred to PCR tubes and collected using a magnetic stand. The supernatant was replaced with 20 µl of chilled bead activation buffer (20 mM HEPES, pH 7.9, 10 mM KCl, 1 mM CaCl₂, and 1 mM MnCl₂), and beads were incubated for 10 min at room temperature.

Third-instar larvae were rinsed in PBST, and brains were dissected in PBS within 10 min. For each sample, 25 brains were collected in 200 µl of ice-cold, EDTA-free nuclei extraction (NE) buffer containing 20 mM HEPES (pH 7.9), 150 mM NaCl, 1× cOmplete EDTA-free protease inhibitor (Roche), 0.1% Triton X-100, and 20% glycerol. Following a brief centrifugation, tissue was gently disrupted by passing the suspension through a 30-gauge needle 5–10 times to release nuclei. Nuclei were subsequently pelleted at 1,300 × g for 5 min at 4 °C and gently resuspended in 40 µl of Wash150+ buffer (20 mM HEPES, pH 7.9, 150 mM NaCl, 1× cOmplete EDTA-free protease inhibitor, and 0.05% Triton X-100).

The nuclei suspension was then evenly split between five reactions (∼8 µl each) with 20 µl of activated magnetic beads, mixed by gentle flicking, and incubated at 25 °C for 5 min. Bead-bound nuclei were collected on a magnetic stand and resuspended in 20 µl of antibody dilution buffer consisting of Wash150+ supplemented with 0.5 mM spermidine, 1× cOmplete EDTA-free protease inhibitor, 2 mM EDTA, and 0.12% BSA. Primary antibodies included rabbit anti-CID (Active Motif) for CENP-A profiling, mouse anti-V5 (Thermo Scientific) for ORF1-V5 profiling and rabbit anti-H3K27me3 (Cell Signaling) as a positive control. Rabbit or mouse isotype IgG (EpiCypher) were used as negative controls. All primary antibodies were diluted 1:100 and samples were incubated overnight at 4 °C.

The following day, samples were collected on a magnetic stand and incubated with guinea pig anti-rabbit (1:100) or goat anti-mouse secondary antibodies (1:300) diluted in antibody dilution buffer (20 µl per reaction) for 1 h at 25 °C. Following removal of the secondary antibody solutions, bead-bound nuclei were resuspended in 20 µl of pAG-Tn5 solution containing 1 µl of CUTANA pAG-Tn5 (EpiCypher) in Wash300+ buffer (20 mM HEPES, pH 7.5, 300 mM NaCl, 0.05% Triton X-100, 0.5 mM spermidine, and 1× protease inhibitor). Samples were incubated without agitation for 1 h at 25 °C and washed once with Wash300+ buffer. Tagmentation was then initiated by adding 20 µl of Wash300+ supplemented with 10 mM MgCl₂, followed by incubation at 25 °C for 1 h.

After tagmentation, beads were washed with 10 mM TAPS (pH 8.5), and DNA was released in 5 µl of SDS-TAPS buffer containing 10 mM TAPS (pH 8.5), 0.1% SDS, and thermolabile Proteinase K (NEB). Samples were incubated at 37 °C for 1 h, followed by enzyme inactivation at 55 °C for 15 min.

For library amplification, SDS was neutralized by adding 15 µl of 0.67% Triton X-100. Each reaction then received 2 µl of universal i5 primer, 2 µl of a uniquely indexed i7 primer^73^ and 25 µl of CUTANA High-Fidelity 2× PCR Master Mix (EpiCypher). Libraries were amplified using the following cycling conditions: 58 °C for 5 min, 72 °C for 10 min, and 98 °C for 30 s, followed by 14 cycles of 98 °C for 10 s and 60 °C for 10 s, with a final extension at 72 °C for 1 min and a hold at 8 °C.

Amplified libraries were purified using AMPure XP magnetic beads (Beckman Coulter) at a bead-to-sample ratio of 1.3:1. Following a 10-min incubation, beads were immobilized on a magnetic stand for 5 min, washed once with 500 µl of 80% ethanol for 30 s, and DNA was eluted in 25 µl of 10 mM Tris-HCl (pH 8.0). Library concentration and fragment size distribution were evaluated using an Agilent 4200 TapeStation with D1000 reagents. Libraries were pooled at equimolar concentrations and sequenced on an Illumina NovaSeq X Plus platform using 150-bp paired-end reads.

### CUT&Tag mapping

Raw fastq files of CUT&Tag data were trimmed using trimgalore v0.6.11 with options- paired, nextera, length35, phred33. Read quality was assessed with FASTQC. Reads were mapped to the Drosophila heterochromatin-enriched reference assembly^22^ with bowtie2 v2.5.4. Unique 21-mers were identified in the reference assembly using meryl v1.4.1, following the approach described in Chabot et al., (2024)^32^. K-mers occurring only once were retained, and their corresponding genomic intervals merged. Paired-end alignments were converted to BEDPE format using bedtools v2.31. Mapped read intervals were filtered using overlapSelect GenomeBrowser/20180626. The retained read intervals were used to generate coverage tracks and call peaks with SEACR. After converting the data to a sorted bedgraph via samtools v1.23 and bedtools v2.31.1, SEACR1.3 (Sparse Enrichment for CUT&RUN)^56^ was used with a stringent tag to identify the top 1% of peaks. SEACR analyses with the IgG negative controls were not conducted due to a lack of sufficient read coverage for peak calling. Peaks were then visualized using IGV (Integrative Genomics Viewer). We note that the genome assembly is from the laboratory stock iso1, a background distinct from that of the lines used.

### ORF1 vs CENP-A density analysis

This analysis was adapted from Weinberg et al (2019)^74^. To test whether ORF1-V5 signal follows CENP-A signal, the genome was divided into 500-bp bins. The 21-mer-filtered coverage of each replicate was summed per bin from bigwig files using pyBigWig v0.3.30 in Python v3.13. Bins with fewer than 100 bp of unique 21-mer sequence were removed, as reads cannot be placed there reliably. The signal in each bin was normalized in two steps. First, it was divided by the number of unique 21-mer bp in the bin, to correct for differences in how much of each bin can be mapped. Second, it was divided by the replicate’s total genome-wide signal in millions, to correct for differences in sequencing depth between replicates. The three replicates of each antibody were then averaged, and bins with no CENP-A signal in any replicate excluded, leaving 246,709 bins.

Bins were ranked by pooled CENP-A density and divided into 1,000 equal-sized groups of approximately 247 bins each. The mean ORF1-V5 density of each group was plotted against its CENP-A rank. A quadratic curve was fit to the 1,000 group means by least-squares regression (r^2^ = 0.814). The dashed line shows the log2 CENP-A density of each group, rescaled to the plot, to show the shape of the ranking signal. The y-axis was capped at 1.25 times the 99th-percentile group. The few highest-density groups that exceed this limit are denoted with triangles at the top edge but were included in the fit. Analyses and plots were done in R v4.5.3 using data.table v1.18.2.1 and ggplot2 v4.0.2.

### CENP-A and V5 replicate comparisons

Reproducibility between replicates for both CENP-A and V5 signal was measured using 500-bp bins. Signal was expressed as log2 counts per million, with empty bins being assigned a value of 0.01 so they could be included. Bins that were empty in all three replicates were excluded. The spearman rank correlation was calculated for every pair of replicates in two regions: centromeric and non-centromeric. Centromeric bins were defined as bins that were from the centromere contigs only: Contig79 (CenX), Y_Contig26 (CenY), Tig00057289 (Cen2), 3R_5 (Cen3), Contig119 (Cen4)^22^. Correlations were displayed as heatmaps using ggplot2 v4.0.2 in Rv4.5.3.

### Permutation Test

To test whether peaks fall in regions of interest more often than expected by chance, a permutation test adapted from Gel et al (2016)^75^ was performed in R v4.5.3 using data.table v1.18.2.1. Peaks were called for each replicate with SEACR 1.3 in stringent mode at a threshold of 0.01 (top 1%). For each peak set, the observed overlap was calculated as the total number of base pairs of peak lying within the target region, counting overlapping peaks only once. To build a null distribution, each peak set was shuffled 1,000 times. Each replicate’s peak kept its original width but was placed at a random position within uniquely mappable DNA, defined as the unique 21-mer intervals of the assembly (approximately 120.4 Mb of the genome was mappable). Peaks that would extend past the end of a contig were reshuffled.

Each replicate was shuffled separately, and every replicate was compared only with its own random placements. Replicates were then pooled by averaging. The observed value was the mean overlap of the three replicates, and the null distribution was built by averaging the three replicates’ overlaps for each of the 1,000 shuffles. The expected overlap is the mean of this null distribution, and enrichment is reported as observed/expected (O/E). Two-sided empirical P values were calculated as p = 2 x min(n≥obs+1, n≤obs+1)/1,001, where n≥obs and n≤obs are the numbers of shuffles at or above, and at or below, the observed mean overlap. The smallest possible value is therefore 0.002.

Three comparisons were made: CENP-A peaks at the five centromere contigs, ORF1-V5 peaks at the five centromere contigs, and ORF1-V5 peaks at the reproducible CENP-A peaks. Reproducible CENP-A peaks were defined as base pairs covered by CENP-A peaks in at least two of the three replicates, identified with bedtools multiinter and merged with bedtools merge (bedtools v2.31.1). Histograms were made with ggplot2 v4.0.2. Each panel’s x-axis is scaled to its own null distribution.

## Statistical analyses

For larval brain image quantification, each brain was an independent biological replicate. For each brain, we calculated the mean foci count or percentage specified in the figure legend. These values were used to calculate the mean ± SD across brains and perform statistical comparisons. Paired comparisons used measurements from the same brain. Numbers of brains and cells scored per brain are reported in the figure legends.

Percentages and averages were calculated using Excel (Microsoft). Statistical analyses were performed using Prism (GraphPad). Quantifications from larval brains are represented as a mean ± SD using unpaired or paired t-tests to determine statistical significance. Quantification of eye organization is represented as percentages in a stack graph using Chi-squared to determine statistical significance.

Graphs were constructed using Prism (GraphPad) and assembled into figures using Illustrator (Adobe).

## Supplemental Figures

Figure S1. eJockey-3 expression drives deleterious phenotypes (related to Fig. 1).

a. Distribution of γH2A foci per cell in larval brains with (+) or without (−) induction of eJockey-3 or R2 expression. Cells were grouped by the number of foci (0, 1, 2, or ≥3). N = 3 brains per genotype and condition; n = 162 cells per brain.
b. Representative images of adult eyes classified as normal (no disorganization), mildly affected (>0% to ≤50% disorganization), or severely affected (>50% disorganization). Red dashed outlines mark the eyes.
c. Percentages of adults in each eye phenotype category shown in B following eye-GAL4–driven eJockey-3 expression, compared with eJockey-3 controls lacking GAL4 and eye-GAL4 controls lacking eJockey-3. n = 15 flies per cross. ****P < 0.0001, chi-squared test.
d. Percentage of pupae that eclosed following Act5C-GAL4–driven eJockey-3 expression, compared with eJockey-3 controls lacking GAL4 and Act5C-GAL4 controls lacking eJockey-3. Bars show mean ± SD from three independent crosses; n = 89–138 progeny per genotype. ****P < 0.0001, unpaired t-test.

Figure S2. eJockey-3-Ty expression and rDNA colocalization (related to Fig. 2).

a. Relative eJockey-3-Ty RNA expression measured by RT-qPCR in whole larvae following induction with Act5C-GAL4. Transgene RNA was detected using a barcode-specific primer pair, normalized to Rp49, and expressed relative to uninduced controls. Bars show the mean ± SD of three cDNA preparations from separate pools of 10 larvae each. **** P < 0.0001, unpaired t-test.
b. Representative combined immunofluorescence/FISH images of third-instar male larval brain monolayers expressing eJockey-3-Ty or R2-FLAG under elav-GAL4. Ty (eJockey-3 ORF2p) or FLAG (R2) signal is shown in yellow, rDNA in green, and DNA stained with DAPI in magenta. Individual channels are shown in grayscale. Dashed boxes indicate regions enlarged in the insets; fluorescence intensity profiles along the indicated lines are shown to the right.
c. Percentage of nuclear epitope foci colocalizing with rDNA in brains expressing the indicated constructs. Bars show mean ± SD (N = 3 brains per genotype; n = 103 cells per brain). *** P < 0.001, unpaired t-test.

Figure S3. Maternal eJockey-3 expression impairs embryonic development (related to Fig. 3).

a. Distribution of embryonic stages among progeny of mothers expressing (induced) or carrying but not expressing (uninduced) the eJockey-3 transgene. Embryos were collected over three 12 hr intervals from laying and fixed. Each dot represents one embryo; bars show mean ± SD of 92 and 68 embryos from uninduced and induced genotypes respectively. ****P < 0.0001, unpaired t-test.
b. Representative images of morphologically normal embryos at stages 4, 9, and 13 from mothers expressing eJockey-3. DAPI is shown in grayscale.

Figure S4. eJockey-3 ORF1 & ORF2 expression (related to Fig. 4).

Relative eJockey-3-ORF1-V5 & eJockey-3-ORF2-FLAG RNA expression measured by RT-qPCR in whole larvae following induction with Act5C-GAL4. Transgene RNA was detected using a barcode-specific primer pair, normalized to Rp49, and expressed relative to the corresponding uninduced controls. Bars show the mean ± SD of three cDNA preparations from separate pools of ten larvae each. **** P < 0.0001, unpaired t-test.

Figure S5. Myc & CenLS ORF2 expression (related to Fig. 5).

Relative MycNLS–ORF2–FLAG and CenLS–ORF2–FLAG RNA expression measured by RT-qPCR in whole larvae following induction with Act5C-GAL4. Transgene RNA was detected using a barcode-specific primer pair, normalized to Rp49, and expressed relative to the corresponding uninduced controls. Bars show the mean ± SD of three cDNA preparations from separate pools of ten larvae each. **** P < 0.0001, unpaired t-test.

Figure S6. Cell cycle dependence of eJockey-3-Ty and R2-FLAG localization (related to Fig. 6).

a. Representative immunofluorescence images of third-instar male larval brain monolayers expressing eJockey-3 under elav-GAL4, showing cells in early mitosis (Early M), mitosis (M), and interphase. Ty is shown in yellow, CENP-A in green, H3S10p in cyan, and DNA stained with DAPI in magenta. Individual channels are shown in grayscale.
b. Representative immunofluorescence images of third-instar male larval brain monolayers expressing R2 under elav-GAL4, showing cells in early mitosis (Early M), mitosis (M), and interphase. FLAG is shown in yellow, CENP-A in green, H3S10p in cyan, and DNA stained with DAPI in magenta. Individual channels are shown in grayscale.
c. Percentage of H3S10p-negative and H3S10p-positive cells with at least one Ty (eJockey-3) or FLAG (R2) focus overlapping DAPI-stained DNA. Bars show mean ± SD (N = 3 brains per genotype; n = 96 total cells scored per brain). ** P < 0.01, paired t-test.

Figure S7. Reproducibility of CENP-A and eJockey-3 ORF1p CUT&Tag profiles (related to Fig. 7).

(A–B) Pairwise Spearman correlations among three replicate CUT&Tag libraries for CENP-A (A) and ORF1-V5 (B) following eJockey-3 induction. Correlations were calculated using signal measured in 500-bp bins within centromeric regions (five contigs; left) or the remainder of the genome (right). Numbers within heatmaps indicate Spearman correlation coefficients. The number of bins included in each analysis is indicated above each heatmap.

### Supplemental tables legends

Table S1. CUT&Tag peak calling for ORF1-V5 & CENP-A ORF1-V5 and CENP-A domain loci, centromeric and non-centromeric. Table shows contig identity and location of peaks defined by SEACR from CUT&Tag data. Size (basepairs) and average SEACR peak signal intensity shown per domain. Related to Fig.7 & S7.

Table S2. Reagents and Materials

Resources used in this study including antibodies (supplier, catalog, working dilution), fly stocks (short name, full genotype, and supplier identifier), oligos (target, application, and sequence), Software (name and manufacturer), and reagents (name, manufacturer, and catalog number). Drosophila stocks generated as part of this study are labeled as such.

Table S3. CUT&Tag peak calling for consensus CENP-A peaks

Reproducible CENP-A domain loci, centromeric and non-centromeric. Table shows contig identity and location of regions called as CENP-A peaks by SEACR in at least two of three CUT&Tag replicates. Size (base pairs) and domain type shown per domain. Related to Fig. 7.

