## Supplementary figures and images for "Preferential recruitment of a metazoan retroelement to CENP-A chromatin"

### Fig. S1

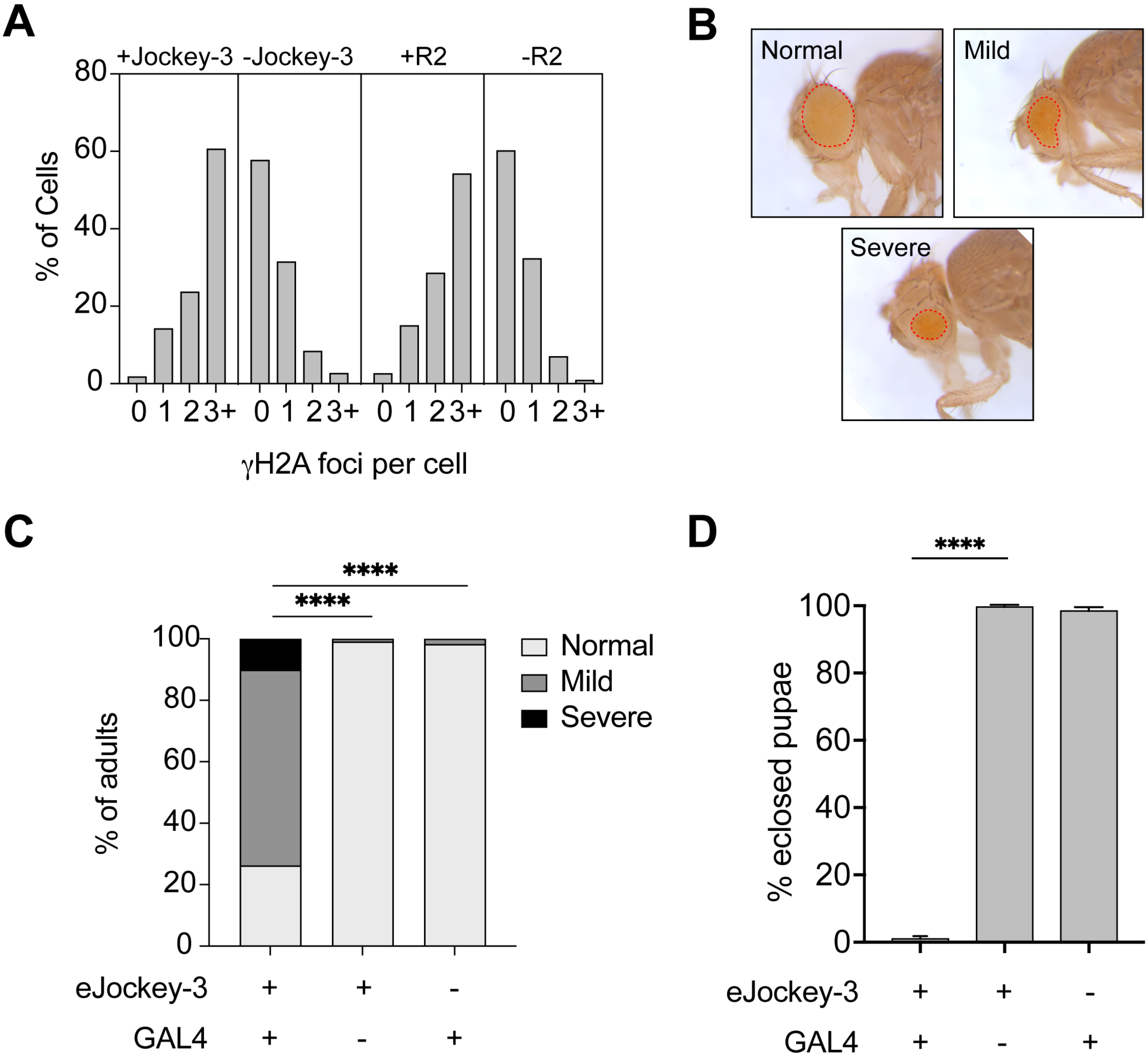

A
+Jockey-3
-Jockey-3
+R2
-R2
% of Cells
80
60
40
20
0
0 1 2 3+
0 1 2 3+
0 1 2 3+
0 1 2 3+
γH2A foci per cell
B
Normal
Mild
Severe
C
****
****
% of adults
100
80
60
40
20
0
Normal
Mild
Severe
eJockey-3 + + -
GAL4 + - +
D
****
% eclosed pupae
100
80
60
40
20
0
eJockey-3 + + -
GAL4 + - +


**Fig. S1**

### Fig. S2

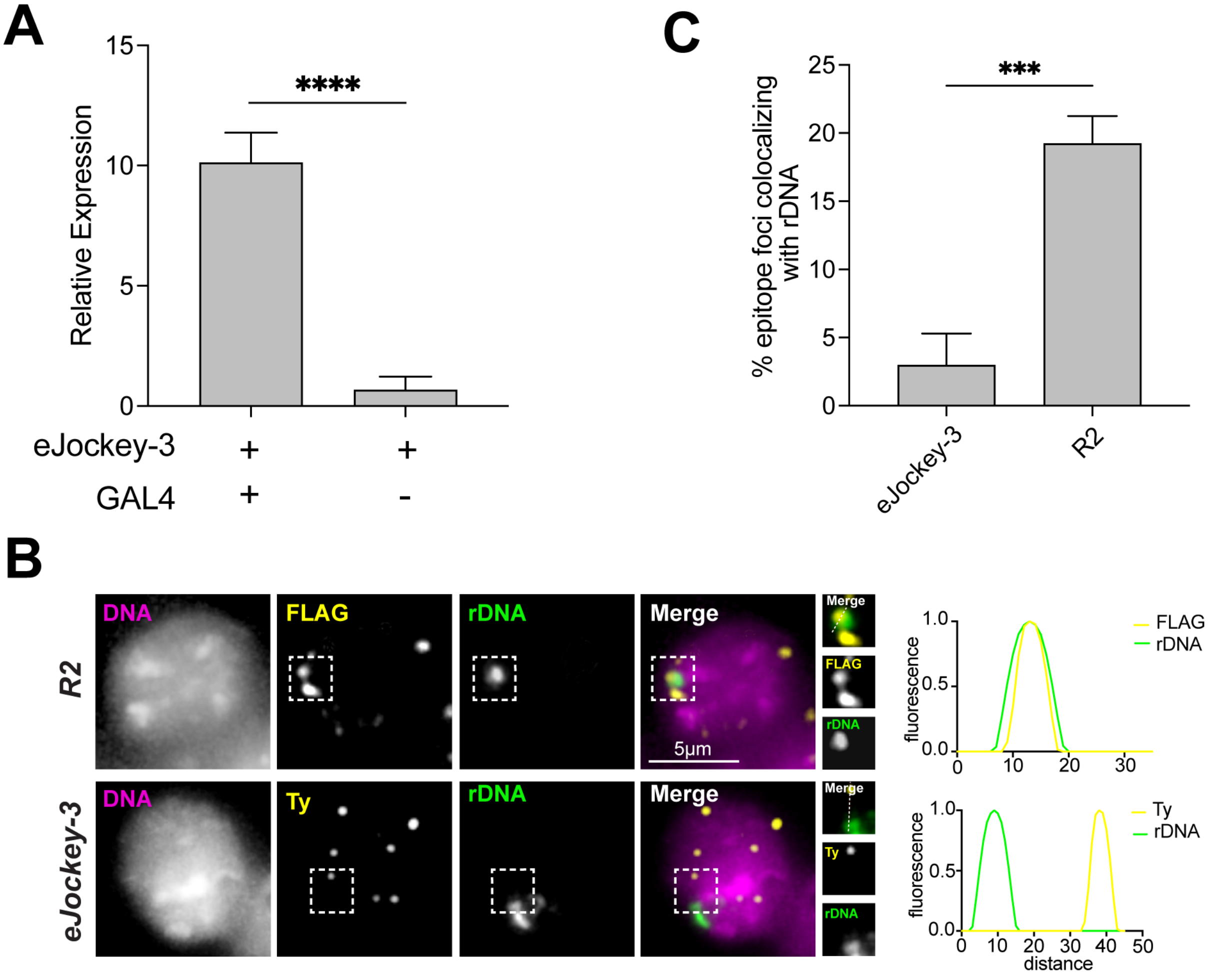


A
Relative Expression
15
10
5
0
****
eJockey-3 + +
GAL4 + -
C
% epitope foci colocalizing with rDNA
25
20
15
10
5
0
***
eJockey-3
R2
B
R2
DNA
FLAG
rDNA
Merge
5µm
Merge
FLAG
rDNA
fluorescence
1.0
0.5
0.0
0 10 20 30
FLAG
rDNA
eJockey-3
DNA
Ty
rDNA
Merge
Merge
Ty
rDNA
fluorescence
1.0
0.5
0.0
0 10 20 30 40 50
distance
Ty
rDNA


**Fig. S2**

### Fig. S3

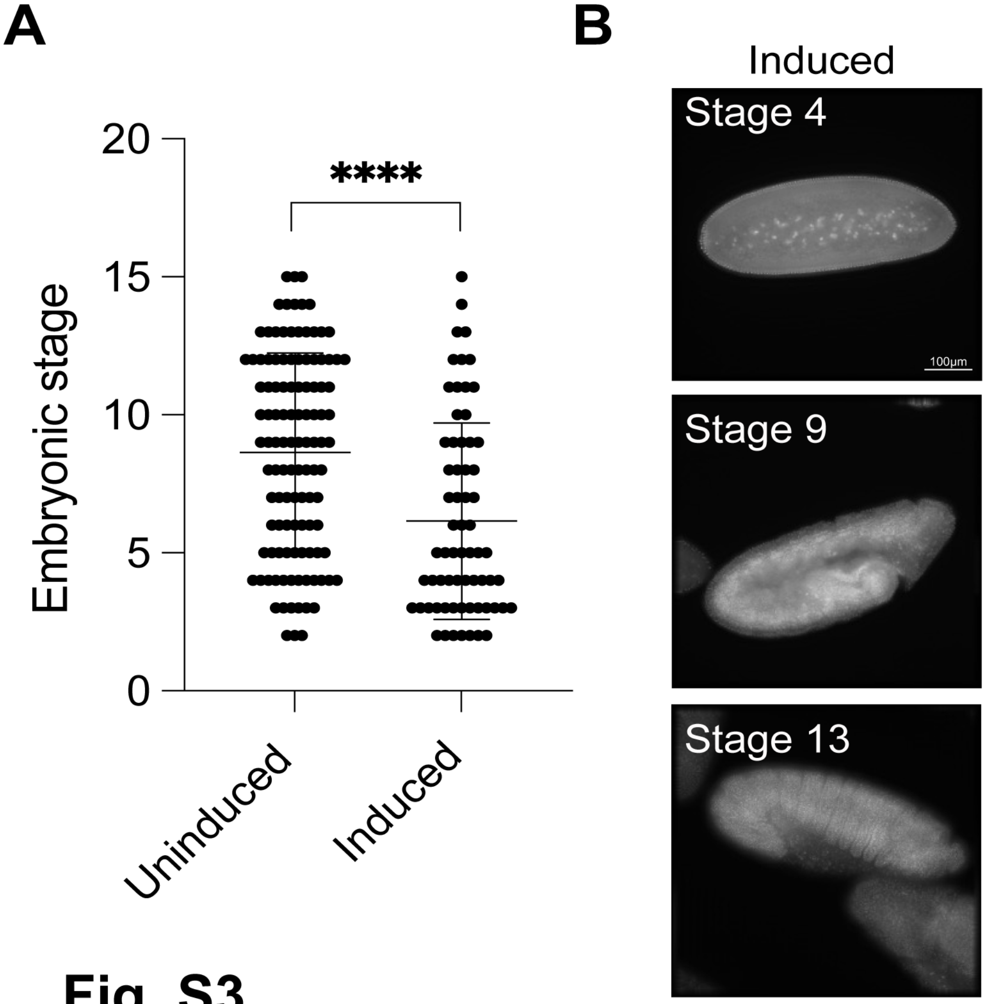

A
Embryonic stage
20
15
10
5
0
****
Uninduced
Induced
B
Induced
Stage 4
100µm
Stage 9
Stage 13


**Fig. S3**

### Fig. S4

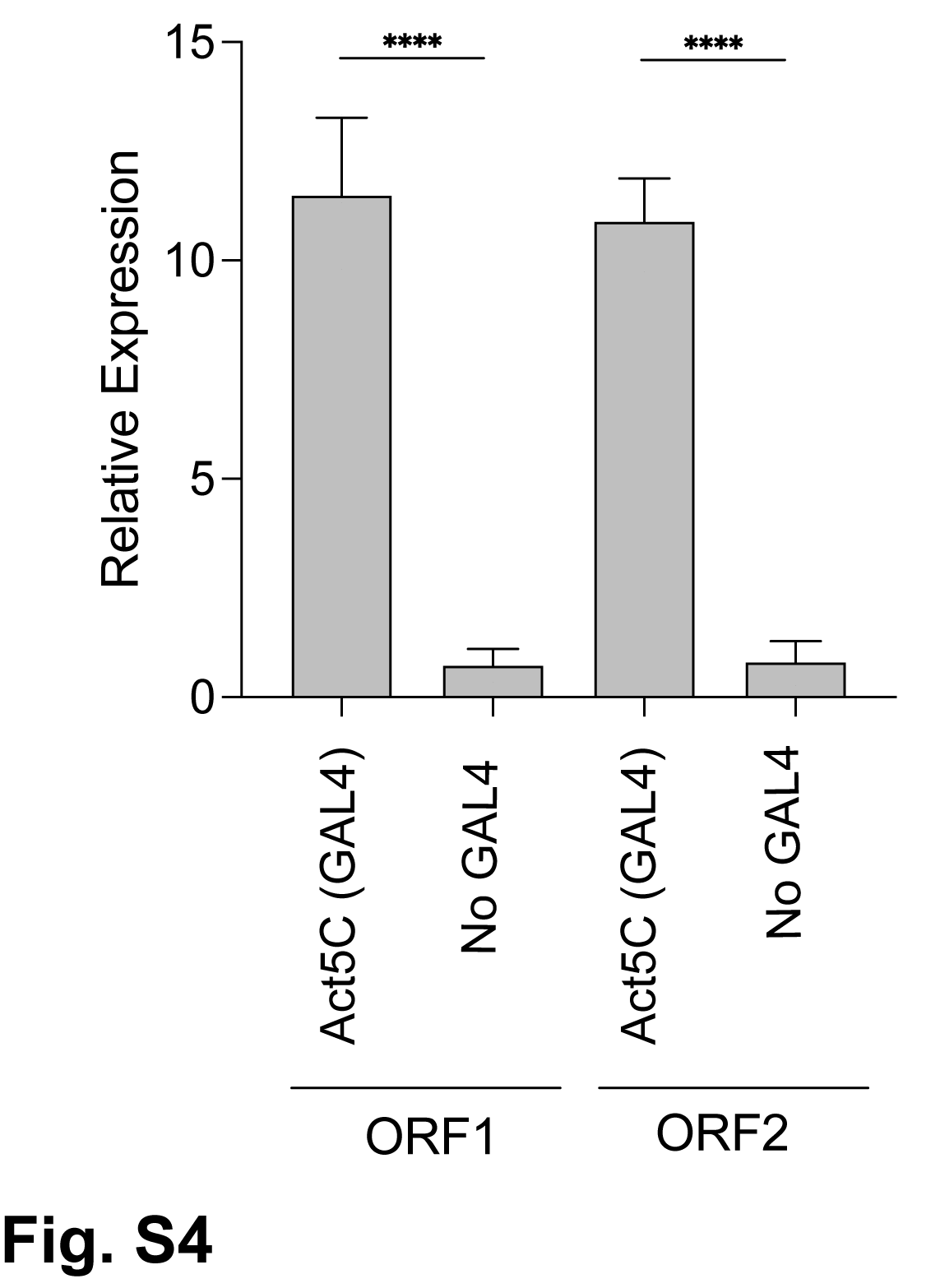

### Fig. S5

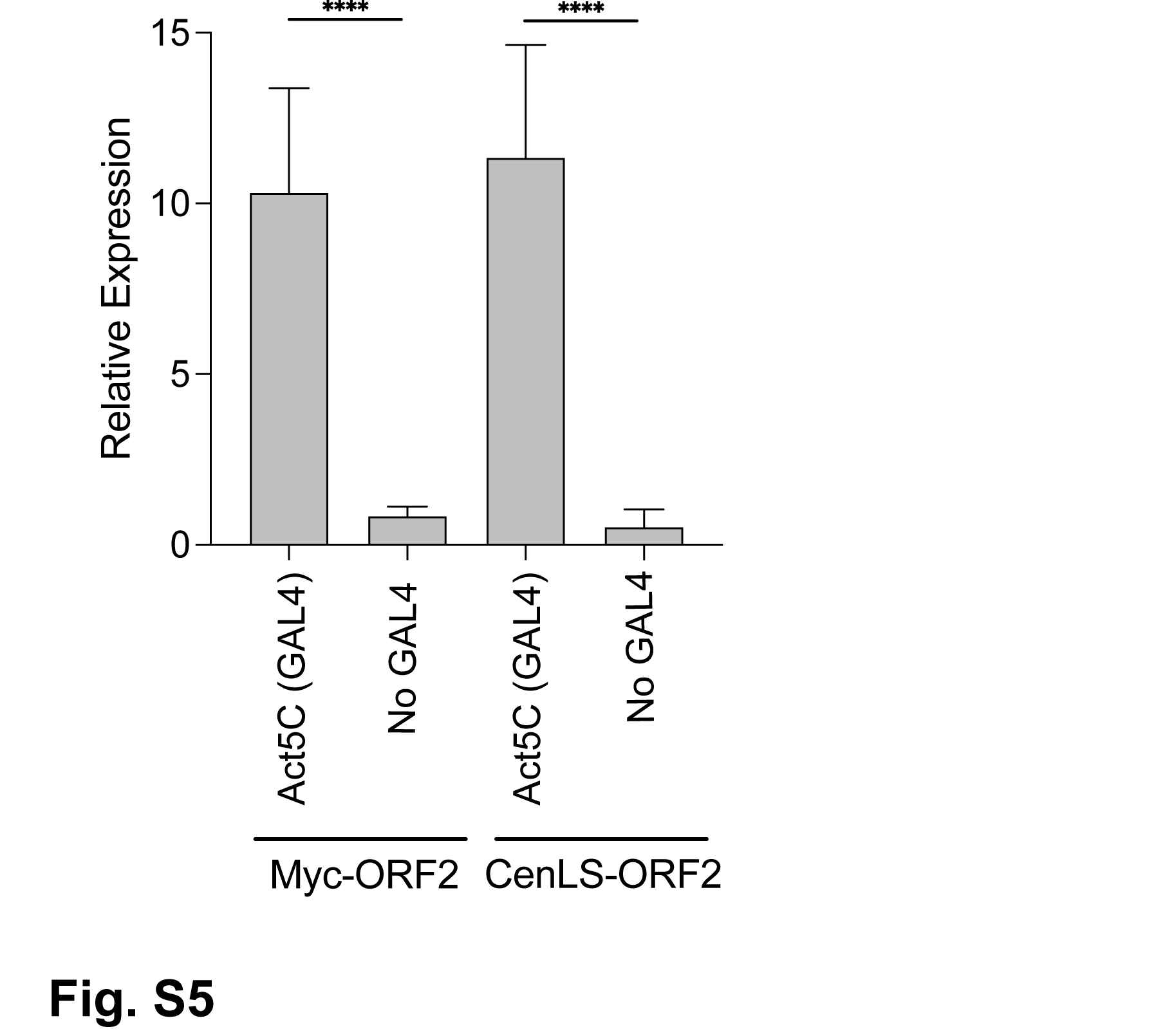

### Fig. S6

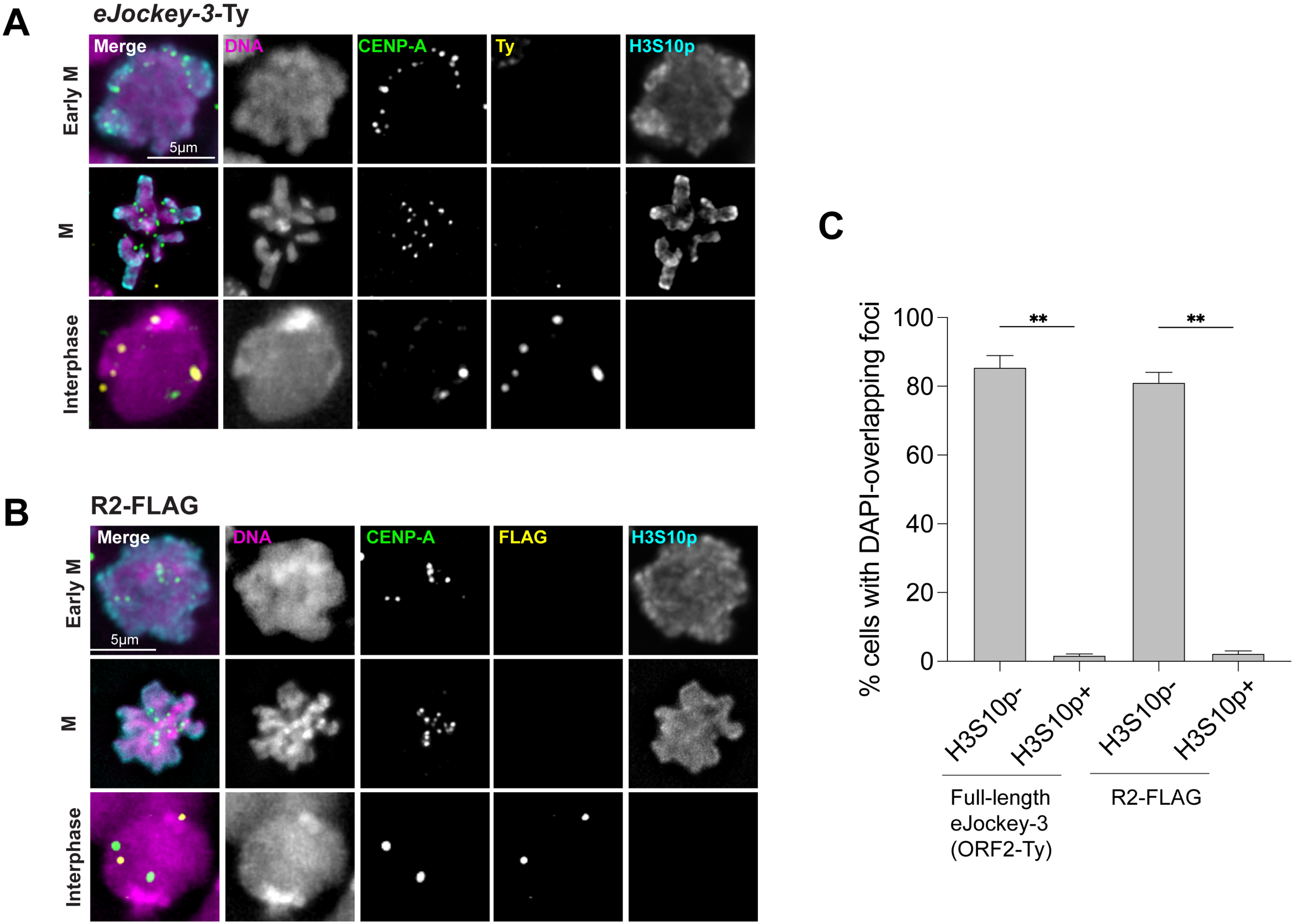


A
eJockey-3-Ty
Merge
DNA
CENP-A
Ty
H3S10p
Early M
5µm
M
Interphase
B
R2-FLAG
Merge
DNA
CENP-A
FLAG
H3S10p
Early M
5µm
M
Interphase
C
% cells with DAPI-overlapping foci
100
80
60
40
20
0
**
**
H3S10p-
H3S10p+
H3S10p-
H3S10p+
Full-length eJockey-3 (ORF2-Ty)
R2-FLAG


**Fig. S6**

### Fig. S7

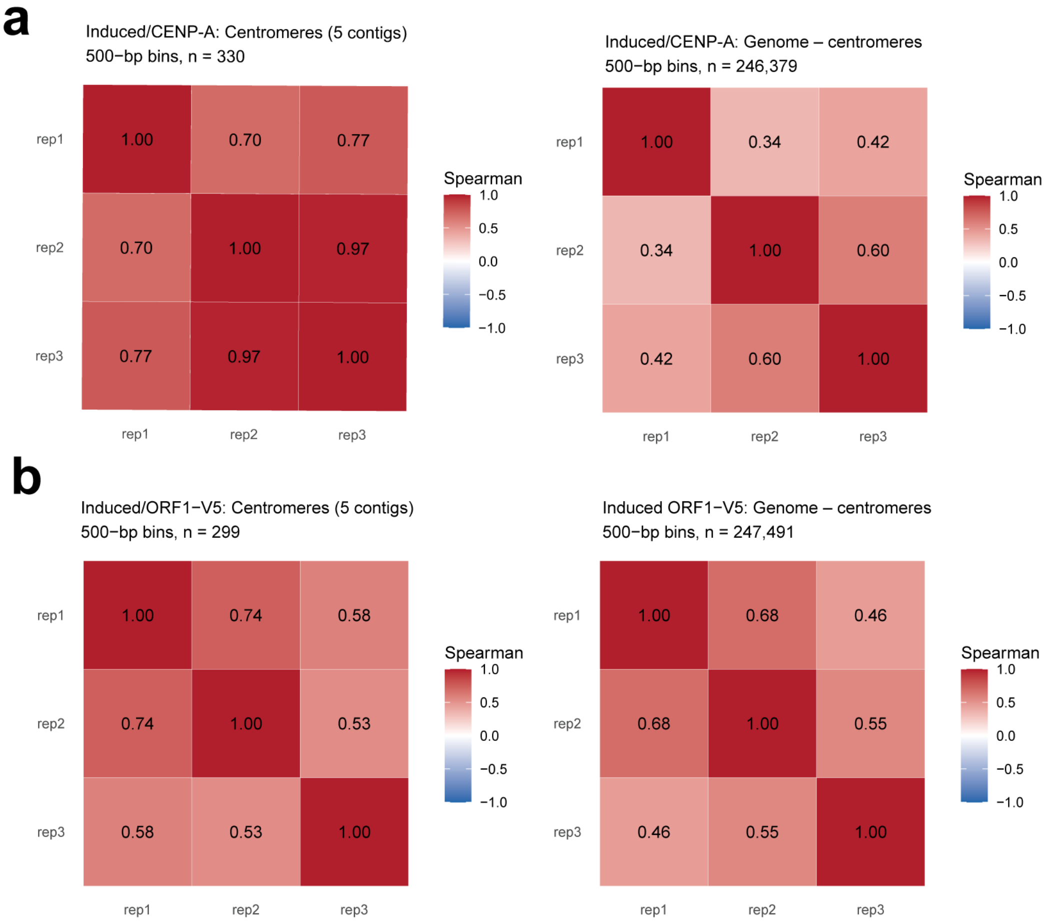

a
Induced/CENP-A: Centromeres (5 contigs)
500−bp bins, n = 330
rep1 1.00 0.70 0.77
rep2 0.70 1.00 0.97
rep3 0.77 0.97 1.00
rep1 rep2 rep3
Spearman
1.0
0.5
0.0
−0.5
−1.0
Induced/CENP-A: Genome – centromeres
500−bp bins, n = 246,379
rep1 1.00 0.34 0.42
rep2 0.34 1.00 0.60
rep3 0.42 0.60 1.00
rep1 rep2 rep3
Spearman
1.0
0.5
0.0
−0.5
−1.0
b
Induced/ORF1−V5: Centromeres (5 contigs)
500−bp bins, n = 299
rep1 1.00 0.74 0.58
rep2 0.74 1.00 0.53
rep3 0.58 0.53 1.00
rep1 rep2 rep3
Spearman
1.0
0.5
0.0
−0.5
−1.0
Induced ORF1−V5: Genome – centromeres
500−bp bins, n = 247,491
rep1 1.00 0.68 0.46
rep2 0.68 1.00 0.55
rep3 0.46 0.55 1.00
rep1 rep2 rep3
Spearman
1.0
0.5
0.0
−0.5
−1.0


**Fig. S7**
